# Phosphomimetic substitutions reveal a phosphorylation-sensitive regulatory region in the C-terminal arm of the fijivirus viroplasm protein P9-1

**DOI:** 10.64898/2026.11.30.769722

**Authors:** Demián Monti, Ravi Kumar, Joyeeta Chakraborty, Romina Frare, Victoria S. Carrillo, Victoria Alfonso, María L. Cerutti, B. V. Venkataram Prasad, Mariana del Vas

## Abstract

Fijiviruses induce cytoplasmic viroplasms that serve as sites for viral RNA replication and particle assembly. The Mal de Río Cuarto virus P9-1 protein is a major structural component of these viral factories, forming higher-order multimers predominantly organized as pentamers of homodimers. Multimerization depends on its C-terminal arm (C-arm) and modulates P9-1 functional properties, yet its regulation remains poorly understood. Here, we investigated how conserved serine residues within the C-arm influence P9-1 oligomerization. Sequence analysis identified two conserved and consecutive serine residues (S331 and S332) within the C-arm. Phosphomimetic serine/aspartic acid (S/D) substitutions revealed position-dependent effects: replacing S331, alone or with S332, strongly impaired multimer formation, whereas substituting S332, alone, had a milder effect. Biochemical and biophysical analyses demonstrated a shift toward smaller oligomeric species consistent with dimers, resembling the phenotype of the C-arm deletion mutant. Consistent with these findings, the S331D and SSxDD phosphomimetic mutants failed to form viroplasm-like structures in insect cells. Phosphoproteomic analysis of purified P9-1 multimers established that P9-1 is phosphorylated in insect cells, with most detected phosphopeptides mapping to a previously identified PEST-containing region. Structural analysis of a recently refined 2.9 Å cryo-EM model positioned S331 within the C-arm-mediated inter-dimer interface and further revealed density compatible with a phosphoserine residue at this position in one subunit. Together, these findings identify P9-1 as a phosphoprotein and reveal a phosphorylation-sensitive regulatory region within the C-arm that controls higher-order P9-1 assembly required for fijivirus viroplasm formation.

**Importance:** Viral replication factories are essential for the multiplication of many RNA viruses, yet the mechanisms regulating their assembly remain poorly understood. We show that the major viroplasm protein of Mal de Río Cuarto virus, P9-1, is phosphorylated and that phosphomimetic substitutions at conserved serine residues within its C-terminal arm disrupt the formation of higher-order oligomers and impair viroplasm-like structure assembly. Biochemical, biophysical, cellular, phosphoproteomic, and structural analyses indicate that phosphorylation may regulate the assembly state of P9-1 without inducing major structural rearrangements. These findings identify P9-1 as a phosphoprotein and reveal a previously unrecognized mechanism that may contribute to controlling the formation and dynamics of replication factories in fijiviruses. More broadly, this work highlights how post-translational modifications can regulate the assembly of viral protein condensates and replication compartments.

## Introduction

Members of the genus *Fijivirus* (family *Spinareoviridae*) are responsible for major diseases affecting maize, rice, and sugarcane worldwide (1). Their genome consists of ten double-stranded RNA segments that are tightly and coordinately packaged within icosahedral viral particles (2). Genome replication and particle assembly occur in specialized cytoplasmic inclusion bodies known as viroplasms, which form early in infection and are essential for efficient viral replication and subsequent systemic spread (3). Fijivirus viroplasms display a complex internal organization, comprising a granular matrix primarily enriched in the non-structural proteins P9-1 and P6, as well as filamentous regions containing P6 together with P5-1. Viral RNA is thought to preferentially accumulate within the granular regions, whereas newly assembled core particles and mature virions are predominantly associated with the filamentous structures (4). Consistent with their central role in viroplasm architecture, expressing P9-1 or P5-1 in insect cells without viral infection leads to the formation of discrete cytoplasmic inclusions, termed viroplasm-like structures (VLSs), with granular or filamentous morphologies, respectively (4, 5).

Mal de Río Cuarto virus (MRCV) is a member of the genus *Fijivirus* (2) and is the etiological agent of the most severe and economically significant viral disease affecting maize crops in Argentina (6). Like other fijiviruses, MRCV can replicate in multiple grass species and in planthopper insect vectors, where it establishes persistent infections (7, 8).

MRCV P9-1 exhibits ATPase activity, RNA-binding capacity, and the ability to self-associate into higher-order assemblies (5). We have recently demonstrated that P9-1 multimerizes into doughnut-shaped assemblies composed predominantly of pentamers of homodimers (~80%) and, to a lesser extent, hexamers of dimers (~20%), both featuring a central pore (9). While P9-1 monomers associate to form dimers through hydrogen bonding and hydrophobic interactions, the formation of higher-order multimers depends on the presence of its 24-residue C-terminal region, hereafter referred to as the C-terminal arm (C-arm). Consequently, deletion of the C-arm yields dimers that cannot further multimerize (9). Importantly, multimerization enhances RNA binding and, in turn, stimulates ATPase activity, underscoring the functional relevance of this structural organization for viral replication (9). More recently, P9-1 was identified as an ATP-independent RNA chaperone whose RNA remodeling activity critically depends on its oligomeric organization. Distinct experimental approaches, including nanobody binding and C-terminal arm deletion, demonstrated this tight coupling between oligomeric organization and RNA remodeling activity (Monti & Chakraborty & Kumar et al., manuscript in preparation). However, it remains unknown whether mechanisms that modulate viroplasm dynamics during infection also affect P9-1 multimerization.

Protein phosphorylation can modulate protein structure, interactions, and function. In both animal and plant viral infections, phosphorylation of viral proteins has emerged as an important regulatory mechanism of RNA virus replication (10, 11). Consistent with this notion, studies on rotavirus have shown that coordinated phosphorylation events play a central role in regulating the assembly and maturation of viral replication factories, highlighting protein phosphorylation as a key determinant of viroplasm dynamics (12, 13).

Beyond regulating protein assembly and function, phosphorylation can also influence protein stability and turnover. PEST sequences are regions enriched in proline (P), glutamic acid (E), serine (S), and threonine (T) that act as signals for rapid proteolytic degradation, primarily through the ubiquitin– 26S proteasome system (14, 15). Diverse molecular cues can regulate PEST-mediated protein degradation, including ligand binding, environmental signals, and phosphorylation (15). Notably, we identified conserved PEST motifs in the fijivirus viroplasm proteins P6 and P9-1, and removing these sequences increased protein accumulation, consistent with a role in regulating protein stability (16). However, the contribution of post-translational modifications such as phosphorylation to P9-1 assembly and viroplasm dynamics remains unknown.

Together, our studies here identify P9-1 as a phosphorylated protein and provide evidence that phosphorylation influences its oligomeric state and stability. By integrating biochemical, structural, and cellular data, we propose that phosphorylation at S331 contributes to the regulation of P9-1 multimerization and viroplasm formation, pointing to a potential regulatory mechanism for controlling viroplasm dynamics in fijiviruses.

## Results

### 1. Conserved serine residues within the C-terminal arm influence P9-1 multimerization *in vitro*

Sequence analysis of fijivirus P9-1 proteins revealed the presence of two consecutive serine residues (positions 331 and 332) that are conserved within the C-terminal arm (**Figure 1**). The alignment of the full-length P9-1 protein is shown in **Figure S1A**. Phosphorylation sites were predicted using NetPhos 3.1 (**Figure S1B**). Notably, S332 is embedded in a D/EXXS/T motif, corresponding to a canonical consensus sequence for casein kinase 1 alpha (CK1α) (17) (**Figure 1, asterisk**).

**Figure 1.**
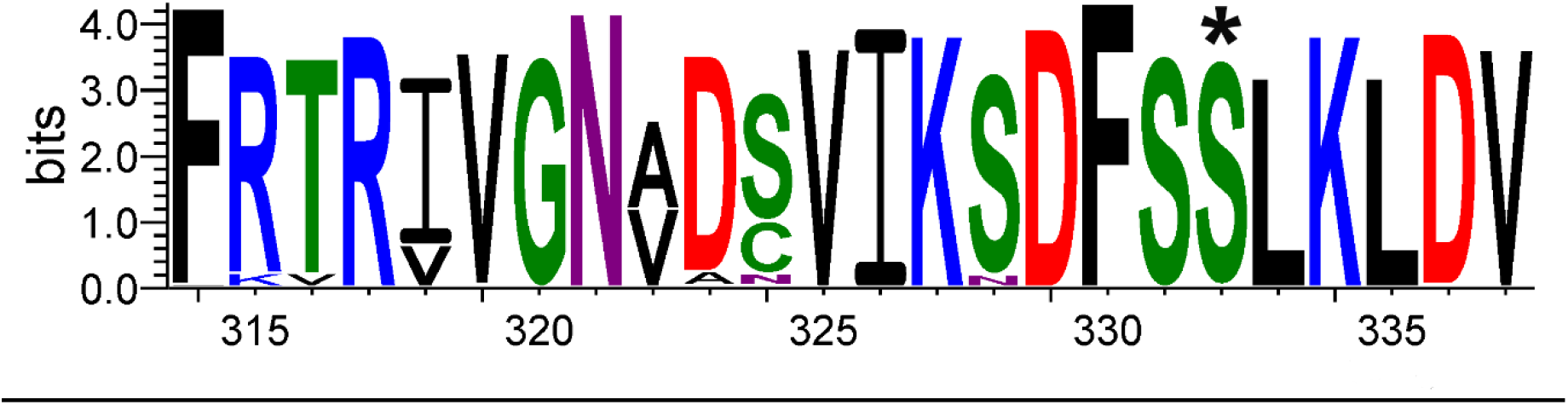
Conservation and predicted phosphorylation of the C-terminal arm of P9-1. Sequence logo generated from a multiple sequence alignment of the last 24 residues of P9-1 from 100 sequences representing all available isolates of Maize rough dwarf virus (MRDV), Mal de Río Cuarto virus (MRCV), Rice black-streaked dwarf virus (RBSDV), and Southern rice black-streaked dwarf virus (SRBSDV). The alignment was used to generate a sequence logo using the WebLogo 3 server. Residues are colored according to WebLogo 3 amino acid chemistry color scheme. The NetPhos 3.1–predicted phosphorylation site at S332 is indicated with an asterisk.

To evaluate the role of these conserved C-arm serines in P9-1 multimerization, both residues were substituted with aspartic acid (D) to generate a phosphomimetic double mutant (SSxDD), as well as the corresponding single mutants (S331D and S332D). In parallel, non-phosphorylatable variants were constructed by substituting either one or both serines with alanine (A) (S331A, S332A, and SSxAA).

Analysis by gradient native gel electrophoresis showed that, consistent with our previous reports, wild-type P9-1 migrated predominantly as multimers, whereas P9-1ΔC-arm migrated as lower-order species compatible with dimers (9). Notably, substitution of S331 with aspartic acid resulted in a marked reduction in P9-1 multimerization, while substitution of S332 produced a milder but reproducible effect. The double phosphomimetic mutant (SSxDD) showed the strongest impairment of multimer formation (**Figure 2**). In contrast, alanine substitutions at these positions did not affect P9-1 multimerization (**Figure 2**).

**Figure 2.**
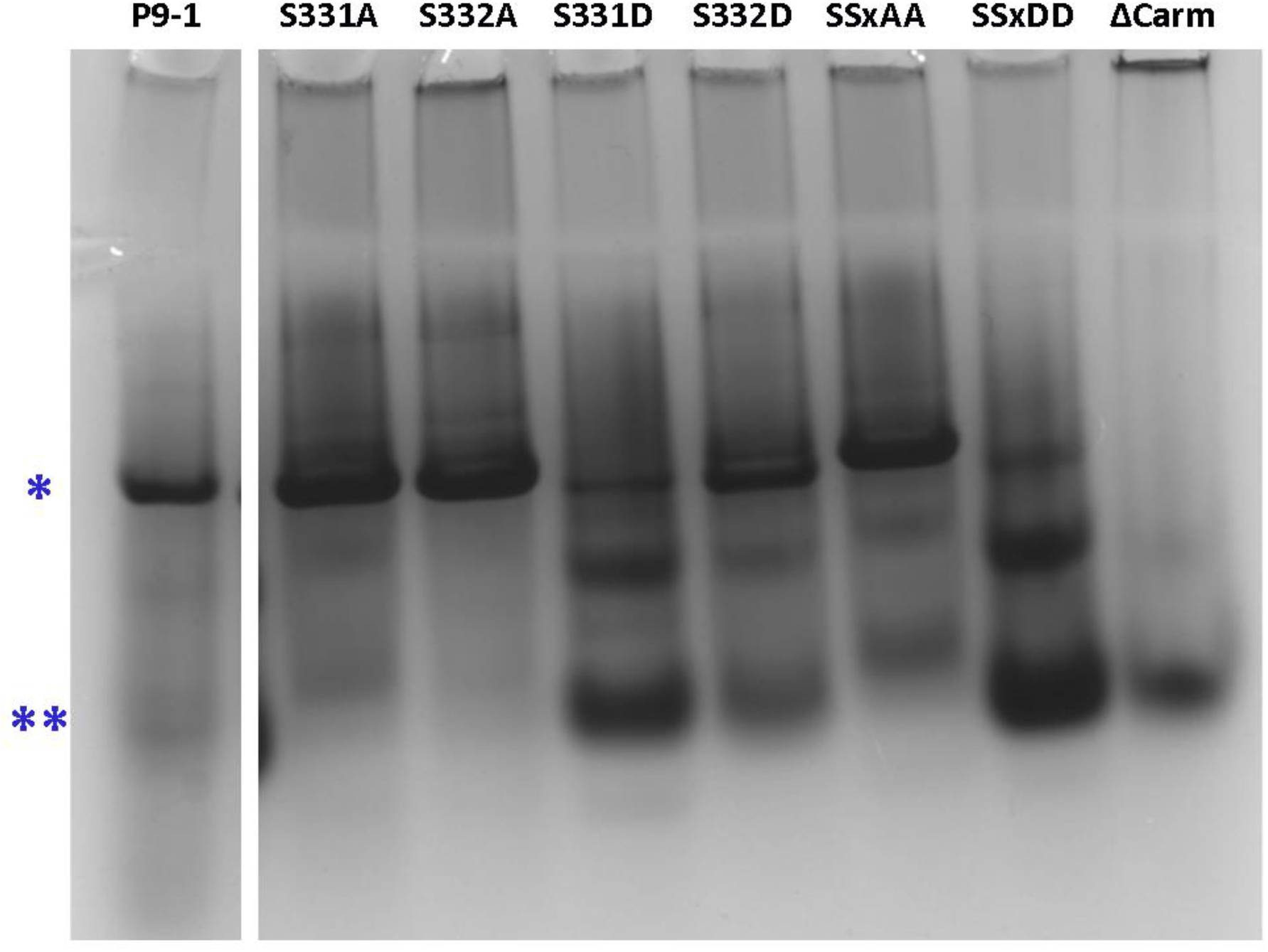
Phosphomimetic substitution of C-arm serines impairs P9-1 multimerization *in vitro*. Gradient native PAGE (4–20%) of wild-type P9-1 and the indicated phosphomimetic mutants. P9-1ΔC-arm, previously shown to assemble predominantly as dimers, is included as a reference. Asterisks indicate dimers (*); double asterisks indicate multimers (**).

Together, these results indicate that phosphorylation-mimicking substitutions at conserved C-arm serines selectively impair P9-1 multimerization *in vitro*, whereas non-phosphorylatable substitutions do not. These findings support a regulatory role for these residues in higher-order P9-1 assembly.

### 2. Size-exclusion chromatography and dynamic light scattering reveal altered oligomeric behavior of P9-1 C-arm mutants

To further characterize the oligomeric states of the C-terminal serine variants, we analyzed the phosphomimetic P9-1 mutants by size-exclusion chromatography (SEC). This approach provides a charge-independent assessment of the hydrodynamic behavior of these protein assemblies, allowing discrimination between dimeric and higher-order oligomeric species. In contrast to wild-type P9-1, which elutes predominantly as a single peak corresponding to a decameric assembly (9), all three phosphomimetic variants displayed two distinct peaks in SEC profiles (**Figure 3**). The first peak eluted near the column void volume (V_0_), consistent with higher-order oligomeric assemblies, whereas the second peak corresponded to species consistent with dimeric P9-1. Among the mutants, S332D displayed two peaks of comparable intensity, suggesting a coexistence of both species. In contrast, S331D and the double phosphomimetic variant (SSxDD) exhibited a strong predominance of the later-eluting peak (dimer), with the higher-order assembly reduced to a minor component.

**Figure 3.**
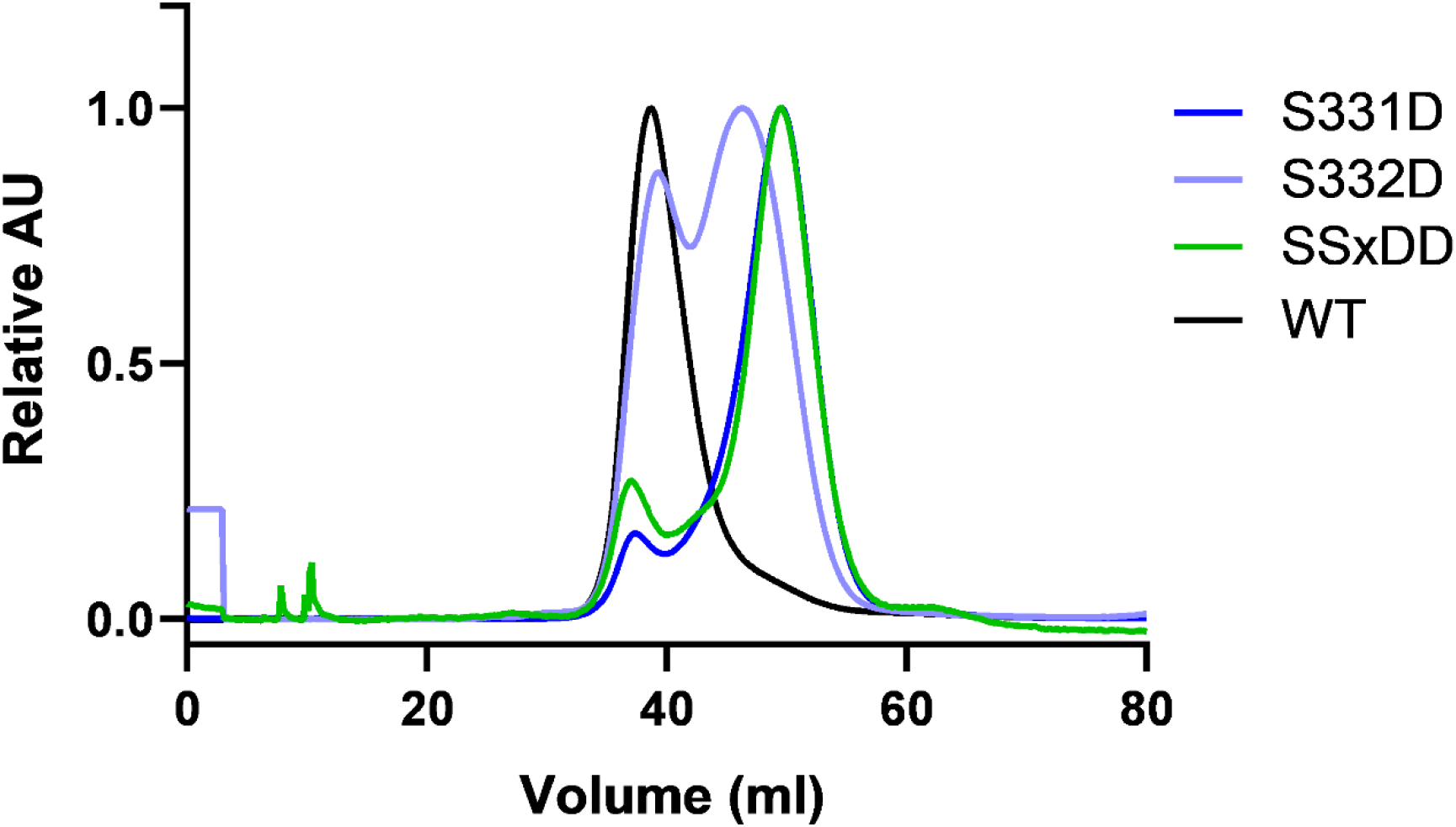
Phosphomimetic substitution of C-arm serines alters the oligomeric behavior of P9-1. Overlay of SEC chromatograms of purified P9-1 and phosphomimetic variants S331D, S332D, and SSxDD (S331D/S332D). Signal intensity is expressed as relative absorbance units (AU).

Native PAGE analysis of fractions from each peak revealed rapid convergence toward similar mixtures of dimeric and multimeric species (**Figure S2**), consistent with a dynamic equilibrium between these states.

These results support the idea that phosphomimetic substitutions at the conserved C-terminal serines destabilize the higher-order P9-1 assemblies while preserving the dimeric unit.

Next, we performed dynamic light scattering (DLS) measurements to independently assess the hydrodynamic diameter (*Dh*) and size distribution of the phosphomimetic variants in solution. DLS analysis of the S331D and SSxDD variants revealed a predominance of particles with a *Dh* similar to that of dimeric P9-1 ΔC-arm (**Figure 4 A,B**). The larger *Dh* observed in the intensity distribution of SSxDD samples (**Figure 4A inset**) likely reflects its inherent instability, which was also evident during purification. In contrast, the S332D mutant exhibited a predominant broad peak overlapping with that of wild-type P9-1 (**Figure 4A**), suggesting a more limited effect on decamer formation compared to the S331D and SSxDD variants. These trends are quantitatively supported by the hydrodynamic diameter values summarized in **Figure 4B**.

**Figure 4.**
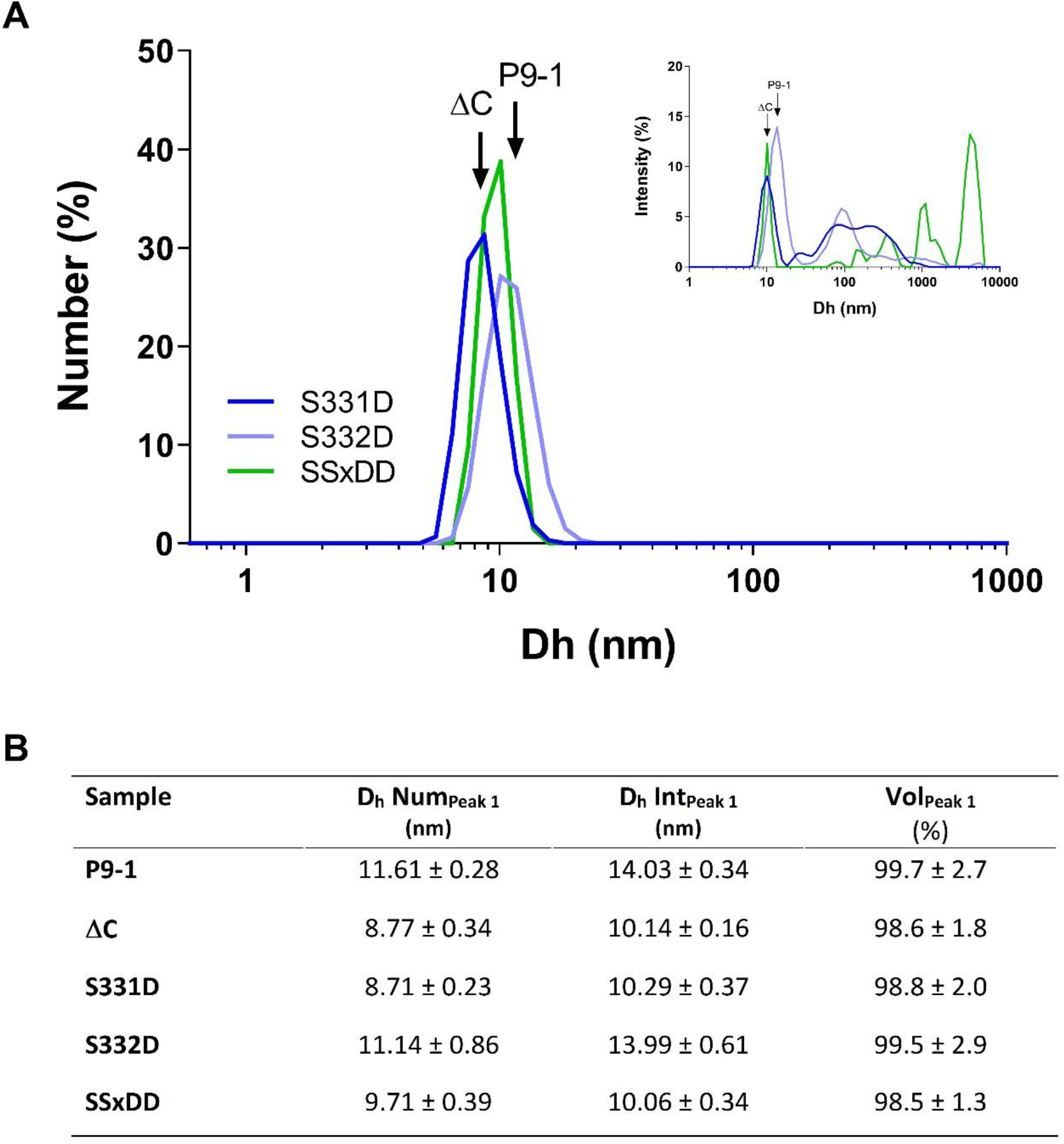
Phosphomimetic substitution of C-arm serines reduces the hydrodynamic diameter of P9-1 toward that of dimeric P9-1ΔC-arm. (**A**) Size distributions by number (%), with intensity (%) distributions shown in the inset. (**B**) Hydrodynamic diameters of the main particle population (Peak 1) obtained from the number (D_h_ Num_Peak 1_) and intensity (D_h_ Int_Peak 1_) distributions, and its relative abundance in the volume distribution (Vol _Peak 1_). Values in (B) represent the mean ± SD (n = 5–6 per sample, each measurement comprising 10–14 runs). ΔC, P9-1 ΔC-arm.

Consistent with the electrophoretic patterns observed in native PAGE (**Figure 2**), these results provide convergent evidence that substitution of S331 with aspartate has a much stronger impact on P9-1 oligomerization than substitution of S332.

### 3. Phosphomimetic substitutions affecting S331 impair formation of viroplasm-like structures in Sf9 cells

Since P9-1 oligomerization is required for viroplasm formation and *in vitro* assays showed that S331D and the double phosphomimetic mutant (SSxDD) shift the protein toward dimeric states (**Figures 2–4**), we next assessed whether these alterations impact P9-1 assembly in a cellular context. To this end, we examined the ability of N-terminal GFP:P9-1 fusion variants to form cytoplasmic viroplasm-like structures (VLS) in Sf9-derived insect cells expressing nuclear-localized mCherry by confocal microscopy. As previously reported, wild-type GFP:P9-1 forms large cytoplasmic inclusions, whereas deletion of the C-terminal arm results in a diffuse cytoplasmic distribution (9). Similarly, both the single phosphomimetic mutant GFP:P9-1 S331D and the double phosphomimetic mutant GFP:P9-1 SSxDD displayed diffuse cytoplasmic fluorescence rather than discrete cytoplasmic inclusions (**Figure 5**), indicating a failure to assemble into visible VLS. Images were acquired under identical settings, and the qualitative differences observed between WT, S331D, and SSxDD were consistent across independent experiments.

**Figure 5.**
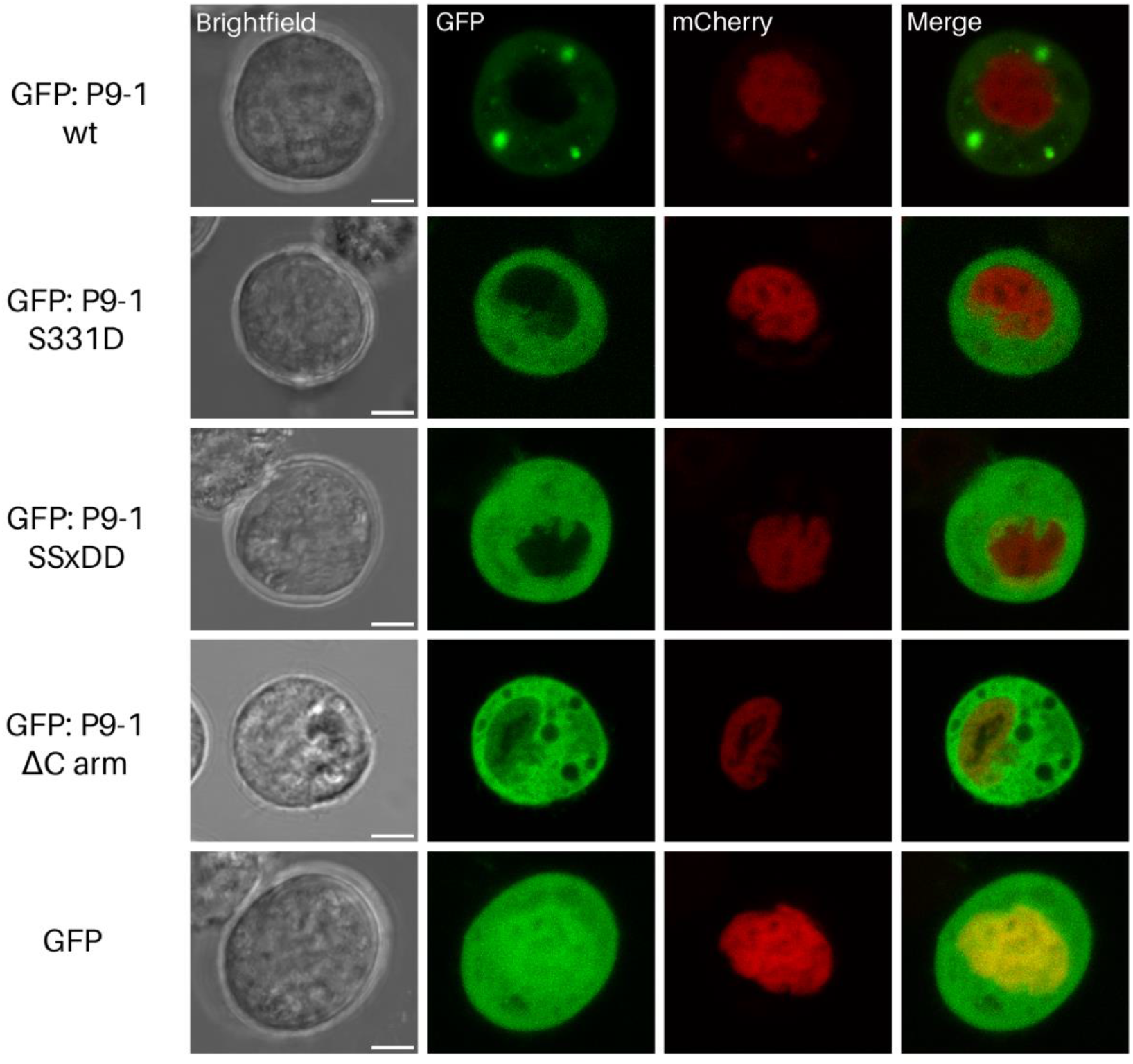
Phosphomimetic substitution of C-arm serines impairs viroplasm-like structure formation *in vivo*. Sf9 cells expressing nuclear-localized mCherry were transfected with constructs encoding GFP alone, wild-type GFP:P9-1 (WT), GFP:P9-1ΔC-arm, GFP:P9-1 S331D, or GFP:P9-1 SSxDD. GFP alone and GFP:P9-1ΔC-arm were included as diffuse-distribution controls. Cells were examined by confocal fluorescence microscopy. Representative images are shown for each construct. GFP fluorescence (green) reveals the subcellular distribution of the expressed proteins, while mCherry fluorescence (red) marks the nucleus. Merged images allow assessment of the intracellular distribution of P9-1 variants and control constructs. Brightfield images are included to visualize overall cell morphology. Scale bars, 5 µm.

Although this assay did not normalize intracellular abundance, the observed differences in subcellular distribution were robust across experiments. Together, these results indicate that SSxDD and S331D phenocopy the effect of C-arm deletion on P9-1 intracellular distribution in Sf9 cells, consistent with a failure to assemble VLS under the conditions tested. The effects of the single-site phosphomimetic mutant S332D on VLS formation remain to be determined.

Overall, these results suggest that mimicking phosphorylation at S331, either alone or together with S332, reduces the formation of higher-order P9-1 assemblies in cells. The diffuse distribution of S331D and SSxDD matches their tendency to form dimers in vitro and resembles the effect of deleting the C-terminal arm. Together, these findings suggest that phosphorylation in this C-terminal region may limit the P9-1 multimerization needed to form VLS.

### 4. LC–MS/MS detects phosphopeptides of P9-1 expressed in Sf9 cells

To determine whether P9-1 is phosphorylated in insect cells, the protein was expressed in Sf9 cells using a baculovirus system and purified by affinity chromatography followed by size-exclusion chromatography. We further isolated P9-1 multimers by native PAGE, subjected the purified protein to tryptic digestion, and enriched phosphopeptides using a commercial phosphopeptide enrichment kit. We then performed phosphoproteomic analysis by LC–MS/MS in two independent replicates.

Phosphoproteomic analysis of purified P9-1 multimers revealed multiple phosphorylated peptides mapping to internal regions of the protein (**Table 1**). Phosphorylated peptides were identified under standard Percolator-based validation criteria (1% FDR at the PSM level). Phosphorylated peptides were consistently detected in the two technical replicates, with 197 peptide–spectrum matches (PSMs) in total, of which 177 corresponded to phosphorylated peptides supporting phosphorylation events within internal regions of P9-1. A large proportion of phosphopeptides (~88%) mapped to the previously described PEST-containing region (16), including peptides exhibiting one or two phosphorylation events, although site localization remained ambiguous between serine and threonine residues in some cases. In addition, a phosphorylated peptide corresponding to an internal non-PEST region was detected, indicating that phosphorylation is not restricted exclusively to the PEST motif. Importantly, the peptide corresponding to the C-terminal arm of P9-1 (NDFSSLK), encompassing residues S331 and S332, was reproducibly detected in both technical replicates (2 PSMs total), but no phosphorylation was observed for this peptide under the conditions tested. Together, this work identifies P9-1 as a phosphoprotein in Sf9 cells by discovery LC–MS/MS, with phosphorylation events predominantly detected within the PEST-containing region and adjacent sequences.

**Table 1.** Phosphopeptides identified in P9-1 by LC–MS/MS. Ambiguous site localizations are indicated (S/T or S). PSMs represent the total number of peptide–spectrum matches summed across two technical replicates.

| **Peptide sequence** | **P9-1 region** | **Modification detected** | **Site localization** | **Replicate(s)** | **PSMs** |
|---|---|---|---|---|---|
| GNSIADLER | Tag-P9-1 | 1× Phosphorylation | [S3] | 1, 2 | 22 |
| GNSIADLER | Tag-P9-1 | None detected | Not applicable | 1, 2 | 3 |
| GNSIADLERR | Tag-P9-1 | 1× Phosphorylation | [S3] | 1 | 1 |
| IEEITIK | P9-1 internal | None detected | Not applicable | 1,2 | 2 |
| TTNQQQISNNEQR | P9-1 internal | None detected | Not applicable | 2 | 2 |
| SESISLK | P9-1 internal | 1× Phosphorylation | [S3] | 1, 2 | 5 |
| HVEGQTEQEENKTESTSSELPAK | PEST containing | 2× Phosphorylation | Ambiguous [S/T] | 2 | 16 |
| HVEGQTEQEENKTESTSSELPAK | PEST containing | 1× Phosphorylation | Ambiguous [S/T] | 1,2 | 93 |
| HVEGQTEQEENKTESTSSELPAK | PEST containing | None detected | Not applicable | 1,2 | 7 |
| KHVEGQTEQEENKTESTSSELPAK | PEST containing | 1× Phosphorylation | Ambiguous [S/T] | 2 | 8 |
| KHVEGQTEQEENKTESTSSELPAK | PEST containing | None detected | Not applicable | 2 | 1 |
| HVEGQTEQEENK | N-terminal to PEST | None detected | Not applicable | 2 | 1 |
| TESTSSELPAK | PEST | 2× Phosphorylation | [S5, S6] | 1 | 1 |
| TESTSSELPAK | PEST | 2× Phosphorylation | [S5; S] | 2 | 3 |
| TESTSSELPAK | PEST | 1× Phosphorylation | Ambiguous [S/T] | 1, 2 | 28 |
| TESTSSELPAK | PEST | None detected | Not applicable | 2 | 2 |
| NDFSSLK | P9-1 C-arm | None detected | Not applicable | 1, 2 | 2 |

Notably, phosphoproteomic analysis of multimer-enriched P9-1 fractions isolated by native PAGE did not detect phosphorylation within the C-terminal arm, despite reproducible identification of the corresponding peptide. This observation raises the possibility that phosphorylation of this region is preferentially associated with non-multimeric species.

This interpretation is consistent with our biochemical and biophysical data showing that phosphomimetic substitutions at S331/S332 shift the equilibrium toward dimeric forms. Although we were unable to directly assess the phosphorylation status of dimer-enriched fractions due to material limitations, our results raise the possibility that C-terminal arm phosphorylation is underrepresented in multimeric assemblies.

### 5. Focused refinement reveals phosphoserine-compatible density at S331 and places this residue within the inter-dimer C-arm interface

Previous structural analyses demonstrated that higher-order oligomerization is mediated by the C-arm, which forms reciprocal contacts with neighboring dimers within the decameric assembly (9). In this arrangement, each C-arm extends toward the opposite protomer of an adjacent dimer. The recently refined 2.9 Å structure (Monti & Chakraborty & Kumar et al., manuscript in preparation) provided an opportunity to further examine the local structural environment of the conserved C-arm serines.

Examination of this refined structure revealed that the C-terminal arm is well resolved along its entire length and shows local resolution comparable to that of the protein core (**Fig. 6A,B**). No evidence of disorder, conformational heterogeneity, or alternative conformations was observed in this region during standard model refinement. Importantly, S331 was located within the C-arm-mediated inter-dimer interface, whereas S332 occupied a distinct local structural environment (**Fig. 6B**), providing structural context for the stronger effect of S331 phosphomimetic substitutions on higher-order oligomerization.

**Figure 6.**
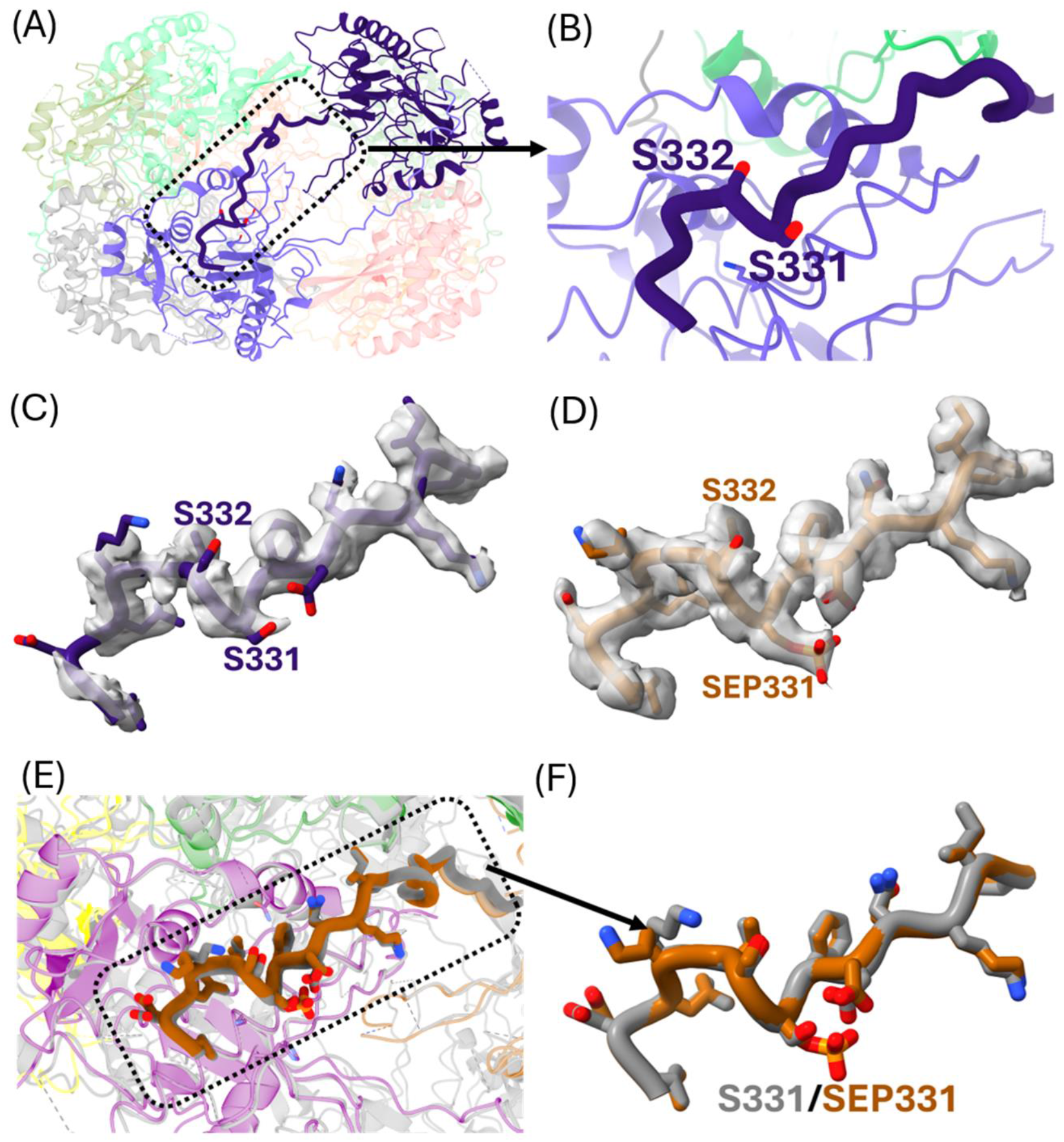
Focused refinement reveals phosphoserine-compatible density at S331 without major structural rearrangements. (**A**) Overall view of the P9-1 decamer highlighting the position of the C-arms, which are displayed with increased thickness for clarity. The black boxed region indicates the area enlarged in B. Different subunits are shown in distinct colors. The figure illustrates the previously described inter-dimer arrangement in which the C-arm of one protomer extends toward the opposing protomer of a neighboring dimer. (**B**) Close-up view of the C-arm region of P9-1 showing the positions of S331 and S332 within the inter-dimer interface in the decamer. (**C**) Cryo-EM density surrounding the S331/S332 region in the conventional 5-fold symmetry-enforced map along with the atomic model (purple). (**D**) Cryo-EM density following focused refinement of the region containing S331 and S332 is shown in orange. Additional density that can be modeled as SEP331 is clearly resolved in this map. (**E**) Local differences surrounding SEP331 (dashed outline) observed by structural superposition of the models from conventional and the focused refinement. The model refined against the 5-fold enforced map is in gray color, and the model following focused refinement is shown with H, I, A, and J subunits colored in burnt orange, purple, forest green, and gold, respectively. (**F**) Close-up view of the superposed S331/SEP331 region from E, highlighting the local differences associated with modeling SEP331. S331 and SEP331 are shown in gray and orange, respectively, with the phosphate group of SEP331 shown explicitly. Oxygen atoms are shown in red and nitrogen atoms in blue according to conventional atomic coloring schemes.

To assess whether the conserved C-arm serines displayed evidence of phosphorylation in the refined structure, focused refinement was performed on selected subunits encompassing the inter-dimer interface. This analysis revealed additional density adjacent to the S331 side chain. Notably, this density could be satisfactorily modeled as a phosphoserine residue (SEP331) in one subunit. Consistent with the phosphoproteomic analysis described above, which failed to detect phosphorylation within the C-terminal arm in multimer-enriched P9-1 fractions, comparable density was not observed following focused refinement at the equivalent position in the other subunits of the decamer (**Fig. 6C,D**). The occurrence of phosphoserine-compatible density only in a single subunit may represent a transient or substoichiometric state that is insufficient to destabilize the assembled P9-1 decamer. Structural comparison between the focused-refined model containing SEP331 and the conventionally refined model revealed no appreciable changes in the overall architecture of the C-arm or the decameric assembly. Differences between the two models were restricted to the immediate environment of residue 331, where additional density compatible with phosphoserine was observed (**Fig. 6E,F**).

Inspection of the local environment surrounding S331 revealed that this residue is positioned proximal to D329 within the same subunit and oriented toward residues contributed by a neighboring dimer (**Fig. 7A**). Modeling a phosphoserine residue at this position (SEP331) places the phosphate group within a local environment that includes D329 as well as residues from the adjacent dimer, including V196, H77, and E200 (**Fig. 7B**). In contrast, S332 is associated predominantly with local contacts within the C-arm and displays a distinct pattern of neighboring residues (**Fig. 7C**).

**Figure 7.**
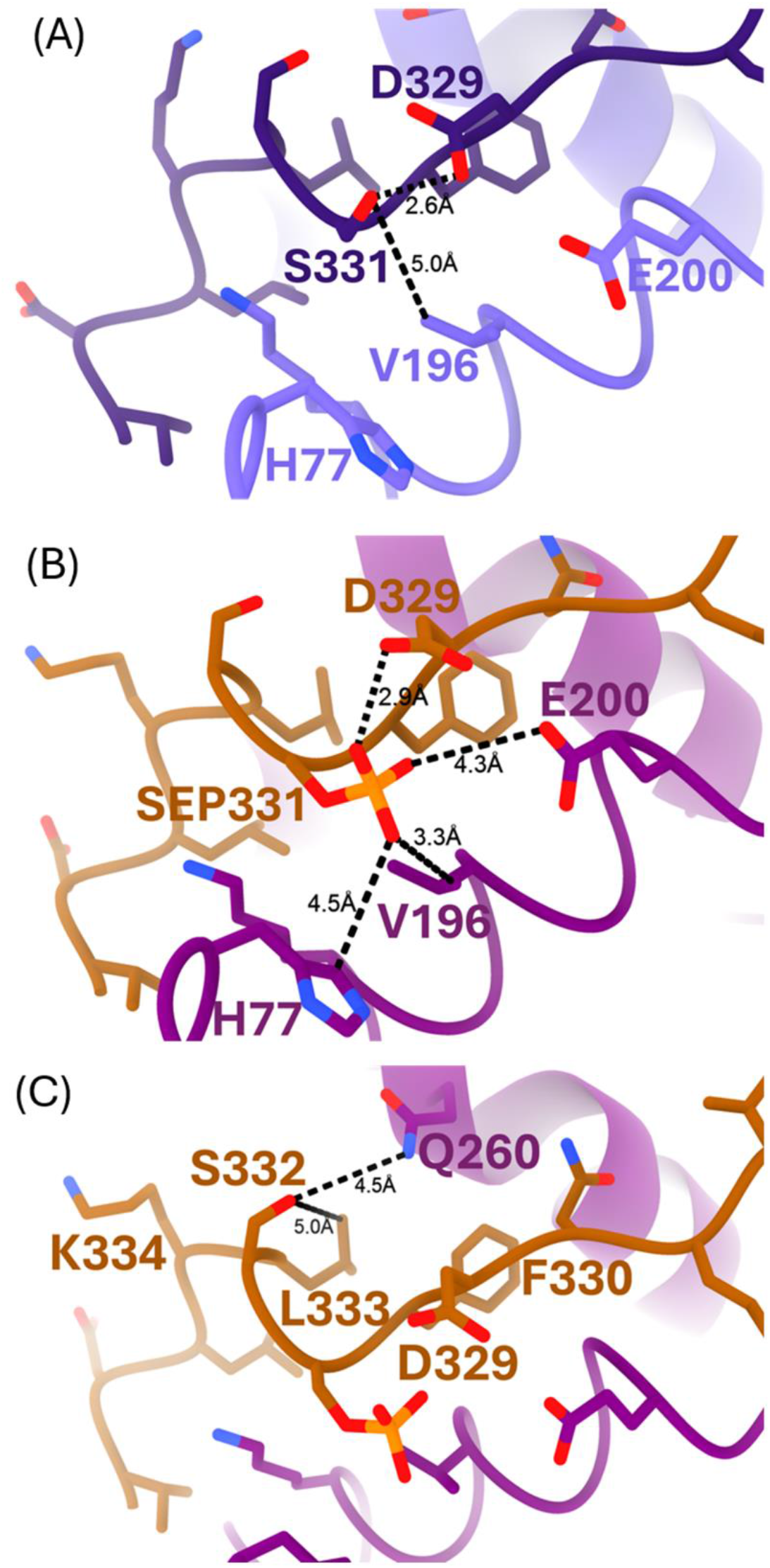
Structural alterations surrounding S331 following conventional and focused refinements. Environment surrounding S331 before focused refinement (A); following focused refinement with modeled SEP331 (B), and S332 (C). Residues from the conventionally refined model are shown in purple, whereas residues and density derived from focused refinement are shown in orange. Dashed lines indicate selected interatomic distances (Å). Oxygen atoms are shown in red and nitrogen atoms in blue following conventional atomic coloring schemes.

Together, these analyses define the local structural environments surrounding S331, SEP331, and S332 and provide a framework for how phosphorylation-like modifications within the C-arm may influence higher-order oligomerization.

### 6. ATP-dependent phosphorylation of bacterially expressed P9-1 occurs within the PEST region

To determine whether bacterially expressed P9-1 could acquire phosphorylated residues under conditions relevant to structural studies, purified P9-1 was incubated in the presence or absence of ATP and analyzed by LC-MS/MS. In the presence of ATP, a single phosphorylation site was identified at S145, corresponding to the phosphopeptide HVEGQTEQEENKTES(+79.97)TSSELPAK (**Supplementary Table S1**). In contrast, no phosphorylated peptides were detected in samples incubated in the absence of ATP. Notably, no evidence of phosphorylation at residues S331 or S332 was detected under either condition. The identified phosphosite, S145, is located within the previously characterized PEST-containing region of P9-1 (16). Although our phosphoproteomic analysis of insect cell-expressed P9-1 did not localize phosphorylation unambiguously to this residue, multiple phosphopeptides mapped to the same PEST-containing segment. Together, these observations provide independent evidence that the PEST region represents a phosphorylation hotspot within P9-1 (**Supplementary Table S1**).

## Discussion

Although significant progress has been made in understanding the structure and function of P9-1 and its homologs in other fijiviruses (4, 9, 18, 19), the mechanisms regulating its multimerization and stability remain largely unknown. P9-1 constitutes a major component of the structural scaffold of fijivirus viroplasms, assembling into decameric structures required for viroplasm assembly and viral replication. The formation of these assemblies depends on the C-terminal arm, which mediates the interaction between dimers to form pentamers of dimers (9). However, little is known about how the assembly and dynamics of these oligomers are controlled within the infected cells. In this study, we identified MRCV P9-1 as a phosphorylated component of fijivirus viroplasms and provided evidence that phosphorylation may modulate both its multimerization and stability.

Our results indicate that phosphomimetic substitutions at the two conserved serine residues (S331 and S332) located in the C-terminal arm of P9-1 influence its oligomeric behavior. These substitutions revealed distinct effects depending on the position of the modified residue. While replacement of S332 with aspartate produced a more balanced distribution between the decameric assembly and a smaller species consistent with dimers, substitutions affecting S331—either alone or in combination with S332 in the SSxDD variant—shifted the equilibrium toward the dimeric form. Notably, S331 is positioned directly within the inter-dimer interface, whereas S332 occupies a distinct local environment, providing a structural rationale for their markedly different phenotypes. The SEC elution profile and hydrodynamic size of this species are consistent with those observed for the C-terminal arm deletion mutant (P9-1 ΔC-arm), supporting its assignment as a dimer. These observations are also consistent with the altered oligomerization patterns detected in native gels.

Importantly, the two serine residues are in close proximity to a conserved acidic residue (D329) within the C-terminal arm. Phosphorylation at S331 and/or S332 would therefore generate a highly negatively charged region, potentially amplifying the local electrostatic environment created by D329. Such a cluster of negative charges could destabilize interactions between dimers within the decameric assembly, thereby favoring the dimeric state. Although this possibility remains hypothetical, it provides a plausible structural framework linking phosphorylation of the C-terminal arm to modulation of P9-1 oligomerization. Taken together, these observations support a model in which residues within the C-terminal arm contribute to the regulation of P9-1 oligomerization and in which phosphorylation-like modifications may shift the equilibrium between decameric and dimeric states of the protein. Although we did not detect phosphorylation at S331 or S332 in either multimer-enriched insect cell samples or ATP-treated bacterially expressed P9-1, our biochemical and biophysical data demonstrate that phosphorylation-like substitutions at these positions strongly influence oligomerization. However, whether these residues undergo phosphorylation in vivo, and under which assembly state(s) such modifications might occur, remains an open question requiring further investigation.

Phosphorylation-dependent regulation of viral protein assembly has been described for other RNA viruses. In rotavirus, for instance, the structural and compositional features of viroplasms have long been described, whereas insights into the regulatory mechanisms controlling their assembly are comparatively recent. Rotavirus viroplasms are formed by the non-structural proteins NSP2 and NSP5. In infected cells, NSP2 is present in two functional pools: a cytoplasmically dispersed pool that preferentially interacts with hypophosphorylated NSP5, and a viroplasm-associated form that interacts with hyperphosphorylated NSP5. Importantly, viroplasm assembly depends on phosphorylation of NSP2 at serine 313 by casein kinase 1α, which promotes NSP2–NSP5 interactions and drives the transition toward viroplasm formation (12, 20). These findings illustrate how coordinated phosphorylation events can regulate the assembly and maturation of viral replication factories by modulating protein–protein interactions within the viroplasm scaffold.

A related regulatory principle has been described for the influenza virus nucleoprotein, where phosphorylation at residues located at or near the homotypic NP:NP interface negatively regulates oligomerization and ribonucleoprotein (RNP) assembly, thereby impairing viral replication (21). In this case, site-specific phosphorylation directly interferes with protein–protein interfaces, shifting the equilibrium toward monomeric forms, and limiting higher-order assembly. Together with our observations on P9-1, these examples support the emerging view that phosphorylation of viral structural or scaffolding proteins can function as a reversible molecular switch controlling higher-order assembly processes required for the dynamic organization of viral replication compartments. Complementing these insights, our phosphoproteomic analysis establishes P9-1 as a bona fide phosphoprotein in insect cells.

Our detection of prominent phosphorylation within the PEST region accounts for the vast majority of identified phosphopeptide spectrum matches. This observation is consistent with the proposal that the PEST-containing segment acts as a regulatory hotspot within P9-1 (16). Interestingly, ATP-dependent mass spectrometric analysis of bacterially expressed P9-1 identified phosphorylation at S145, a residue located within the same PEST-containing segment. Although our phosphoproteomic analysis of insect cell-expressed P9-1 did not localize phosphorylation unambiguously to S145, multiple phosphopeptides mapped to this region, further supporting the proposal that the PEST segment functions as a phosphorylation hotspot within P9-1. In line with previous observations that removal of the PEST motif increases P9-1 stability in both plant and insect cells (16), these findings support a role for this intrinsically disordered segment in controlling protein stability and turnover.

Finally, integrating these results, we propose a conceptual model in which distinct regions of P9-1 contribute to complementary regulatory processes. Phosphomimetic substitutions within the C-terminal arm reveal that this region is highly sensitive to phosphorylation-like modifications and may function as a regulatory module controlling oligomerization and assembly of viroplasm scaffolds. The structural localization of conserved S331 within the C-arm-mediated inter-dimer interface further supports the importance of this region in regulating higher-order assembly. In parallel, phosphorylation within the PEST region, supported by both phosphoproteomic analysis of insect cell-expressed P9-1 and ATP-dependent phosphorylation of bacterially expressed P9-1, may regulate protein stability and turnover. Together, these observations suggest that phosphorylation-dependent regulation of P9-1 may integrate higher-order assembly with protein stability, providing a mechanism for coordinating the formation, remodeling, and lifespan of fijivirus replication factories during infection.

Whether RNA binding to regions proximal to the C-terminal arm, previously implicated in RNA interaction by Wu et al. (19), contributes to the regulation of P9-1 oligomerization remains an important question for future studies. Given that multivalent RNA–protein interactions can promote biomolecular condensation, it will also be important to determine whether P9-1 participates in liquid–liquid phase separation processes underlying fijivirus viroplasm formation, as recently demonstrated for viroplasm assembly in other members of the order Reovirales (22), and whether phosphorylation-dependent changes in oligomerization or protein stability contribute to regulating these assemblies.

## Methods

### Bioinformatic sequence analysis and phosphorylation prediction

Multiple sequence alignments of the MRCV P9-1 protein (UniProt D9U542) and homologs P9-1 proteins from RBSDV (UniProt Q913E4), SRBSDV (UniProt B6SCH3), MRDV (UniProt A0A650ABG4) and FDV (UniProt Q9YX38) were performed using Clustal Omega (23). For figure generation, we performed alignments with MAFFT v7 (24) and visualized them using ESPpt 3 (25). Phosphorylation sites were predicted using the NetPhos 3.1 server (26). A sequence logo was generated using WebLogo3 (27).

### Mutant construction and cloning of expression vectors

The coding sequences of P9-1, P9-1ΔC-arm, and the corresponding phosphomimetic and non-phosphorylatable P9-1 mutants were cloned into the pETGGc vector for cytoplasmic expression in *Escherichia coli* using Golden Gate assembly (28). We used PCR-amplified fragments flanked by SapI restriction sites input material, following the procedure previously described (29). The pETGGc vector was kindly provided by Dr. V. Poignavent and Dr. C. Ritzenthaler (IBMP-CNRS).

The pIB-GW destination vector used for expression of GFP-tagged P9-1 proteins in insect cells was previously described (30). GFP:P9-1 wild-type and GFP:P9-1ΔC-arm constructs were generated using this Gateway-based system as reported previously (9, 30). GFP:P9-1 S331D and GFP:P9-1 SSxDD were generated for the present study by recombination between pCR8/GW/TOPO entry clones (Life Technologies, Thermo Fisher Scientific, USA) carrying the corresponding mutant P9-1 coding sequences lacking the initiation codon and the pIB-GW destination vector.

### Protein production and purification

Recombinant P9-1 and the indicated mutant variants were expressed in bacteria as described previously (29). After immobilized metal affinity chromatography, size-exclusion chromatography was performed on a Hiprep 16/60 Sephacryl S-200 HR column (GE Healthcare Life Sciences, USA) in running buffer (25 mM Tris-HCl and 100 mM sodium chloride, pH 7.6) at a flow rate of 0.8 mL/min. The generation of recombinant baculoviruses for P9-1 expression in Sf9 insect cells was reported (9). Purification of N-terminal His-tagged P9-1 from insect cells was carried out as described (9).

### Native gel electrophoresis

Purified proteins were adjusted to 6 µM and analyzed by native polyacrylamide gel electrophoresis (4-20% gradient gels) under non-denaturing conditions in Tris-glycine buffer. Gels were stained with Coomassie Brilliant Blue.

### Dynamic light scattering (DLS)

The size distribution and hydrodynamic diameter were measured at 20°C using a Zetasizer Nano-S DLS system (Malvern Panalytical, UK) equipped with a low-volume quartz cuvette. Protein samples (0.1-1 mg/mL) were prepared in 25 mM Tris-HCl and 100 mM NaCl (pH 7.5). For each sample, five to six independent measurements, each consisting of 10-14 runs, were performed. Data were processed using the multiple narrow modes model in the Zetasizer software v.8.02 (Malvern Panalytical).

### Fluorescence microscopy

Fluorescence microscopy analyses of transfected Sf-9 RNu cells (31) expressing GFP:P9-1, GFP:P9-1ΔC-arm, GFP:P9-1 SSxDD and GFP:P9-1 S331D were carried out following established protocols (9).

### Preparation of multimer-enriched P9-1 samples for phosphoproteomics

To enrich for multimeric P9-1 assemblies before mass spectrometry, we subjected purified P9-1 to native polyacrylamide gel electrophoresis (6% acrylamide). The gel was pre-run for 30 min at 200 V, and two lanes were loaded with 100 µl of P9-1 (1.19 mg/mL; ~119 µg protein per lane). After electrophoresis, gels were fixed overnight in 30% (v/v) ethanol and 2% (v/v) phosphoric acid, washed three times with distilled water (30 min each), and incubated for 1 h in a staining solution containing 18% (v/v) methanol, 17% (w/v) ammonium sulfate, and 2% (v/v) phosphoric acid. Coomassie Brilliant Blue G-250 was then added (0.5 g l⁻¹), and gels were gently agitated for 24 h. Excess dye was removed by washing with distilled water. The band corresponding to P9-1 multimers was excised with a sterile scalpel and used as starting material for in-gel sample processing and phosphoproteomic analysis.

### Sample preparation and LC–MS/MS analysis

The LC–MS/MS analysis of P9-1 expressed in Sf9 cells was performed at CEQUIBIEM (Centro de Estudios Químicos y Biológicos por Espectrometría de Masa, Argentina). The assay was performed in two technical replicates. Protein samples were reduced with 20 mM dithiothreitol for 45 min at 56 °C and alkylated with 50 mM iodoacetamide for 45 min in the dark. Proteins were then digested overnight with trypsin. Peptides were extracted with acetonitrile, lyophilized, and resuspended in 0.1% trifluoroacetic acid. Phosphopeptide enrichment was performed prior to mass spectrometry analysis using High-Select™ TiO2 Phosphopeptide Enrichment Kit (Thermo Fisher Scientific, USA). Samples were desalted using C18 ZipTips (Merck, Germany). Peptide mixtures were analyzed by nano-liquid chromatography coupled to tandem mass spectrometry (nanoLC–MS/MS) using an EASY-nLC 1000 system (Thermo Fisher Scientific, USA) interfaced with a Q Exactive Orbitrap mass spectrometer (Thermo Fisher Scientific, USA) equipped with a nano-electrospray ion source. Peptides were separated on a reverse-phase EASY-Spray Accucore C18 column (75 µm × 150 mm, 2 µm particle size) maintained at 35 °C, using a linear gradient of solvent B (acetonitrile with 0.1% formic acid) in solvent A (water with 0.1% formic acid) at a flow rate of 200 nL min⁻¹. The gradient increased from 5% to 35% solvent B over 100 min, followed by a high-organic wash. Mass spectrometry data were acquired in positive ion mode using a data-dependent acquisition method. Full MS scans were recorded in the Orbitrap analyzer at a resolution of 70,000 over an m/z range of 400–2000, followed by higher-energy collisional dissociation (HCD) MS/MS scans of the top 12 most intense precursor ions at a resolution of 17,500, with dynamic exclusion enabled.

### Mass spectrometry data analysis

Proteome Discoverer (v2.2; Thermo Fisher Scientific, USA) was used for protein identification. Database searches were performed against a custom database containing the MRCV P9-1 protein sequence and *Spodoptera frugiperda* proteins. Trypsin was specified as the proteolytic enzyme, allowing up to two missed cleavages. Precursor ion mass tolerance was set to 10 ppm, and fragment ion mass tolerance to 0.05 Da.

Carbamidomethylation of cysteine residues was set as a static modification, whereas oxidation of methionine and phosphorylation of serine, threonine, and tyrosine residues were included as dynamic modifications. Peptide-spectrum matches (PSMs) were validated using Percolator with a target–decoy strategy, applying a false discovery rate (FDR) threshold of 1% at the PSM level. Protein identifications were inferred from high-confidence peptides, requiring a minimum of two unique peptides.

### Structural analysis of the S331 phosphorylation site

Detailed procedures for model building and focused refinement of these structures are described previously (Monti & Chakraborty & Kumar et al., manuscript in preparation). Close examination of the density map following focused refinement showed clear extra density associated with S331. We modeled this as phosphoserine (SEP331) using Coot(32), followed by real-space refinement in PHENIX against the cryo-EM map obtained after focused refinement(33). The local interaction environment of SEP331 and S332 was examined using the refined atomic coordinates. Interatomic distances between SEP331/S332 and neighboring residues were measured in UCSF ChimeraX and are reported in Å (34). Structural figures, including molecular representations, density visualization, structural superpositions, residue labels, and distance measurements, were generated using UCSF ChimeraX.

### LC–MS/MS analysis of ATP-treated bacterially expressed P9-1

Bacterially expressed P9-1 (25 µM) was incubated in 20 mM HEPES (pH 7.8), 100 mM NaCl, and 1 mM MgCl₂ in the presence or absence of 1 mM ATP at 37°C for 1 h. Following incubation, samples were flash-frozen in liquid nitrogen and shipped on dry ice to the UTMB Mass Spectrometry Facility (Galveston, TX, USA) for LC–MS/MS analysis.

Samples were processed according to the facility’s standard proteomics workflow. Proteins were digested with trypsin, and the resulting peptides were purified prior to LC–MS/MS analysis. Peptides were separated by liquid chromatography and analyzed on an Orbitrap Fusion mass spectrometer. Raw data were searched against the MRCV P9-1 protein sequence, with phosphorylation of serine, threonine, and tyrosine residues included as variable modifications to enable phosphosite identification and localization.

## Supporting information

All supplementary figures and tables

## Acknowledgments

This work was supported by the Argentine Research Council (CONICET), and the National Agency for the Promotion of Science and Technology of Argentina (ANPCyT) under grants PICT 2021--I-A-00546. B.V.V.P. acknowledges grant support from NIH grant AI360340. D.M. acknowledges a Fulbright-INTA Research Fellowship that enabled a research stay at Baylor College of Medicine (Houston, USA). The authors thank Sofía A. Sánchez and Luciana L. Villafañe for their contributions during the early stages of this project. The authors also thank Laura Inés Ramos for technical assistance and Julia Sabio y García for technical assistance in confocal microscopy. The authors further thank Dr. Nicolás Ayub for providing the phosphopeptide enrichment reagents used for the phosphoproteomic analyses.

## Author contributions

M.d.V. and D.M. conceived and supervised the project. D.M. designed the mutagenesis experiments, and together with M.d.V. generated all constructs for mutant protein expression. M.d.V., D.M., and V.S.C. expressed and purified the proteins and performed native gel electrophoresis analyses. R.K., J.C., D.M., and B.V.V.P. performed structural analyses and interpreted the cryo-EM models. M.L.C. performed DLS measurements. V.A., D.M., V.S.C., and M.d.V. performed in vivo experiments. M.d.V. and R.F. prepared the samples for phosphoproteomic analyses. R.K. performed the proteomic analyses. M.d.V. and B.V.V.P. acquired funding. M.d.V., D.M., and B.V.V.P. wrote the manuscript, with contributions and revisions from all authors.

## Data availability

The mass spectrometry datasets generated during this study have been deposited in the PRIDE repository. Accession numbers will be provided upon assignment and data release.

## References

1. Zhang L, Wu N, Ren Y, Wang X. 2021. Insights Into Insect Vector Transmission and Epidemiology of Plant-Infecting Fijiviruses. Front Microbiol. Frontiers Media S.A. 10.3389/fmicb.2021.628262.

2. Matthijnssens J, Attoui H, Bányai K, Brussaard CPD, Danthi P, del Vas M, Dermody TS, Duncan R, Fāng Q, Johne R, Mertens PPC, Jaafar FM, Patton JT, Sasaya T, Suzuki N, Wei T, Consortium IR. 2022. ICTV Virus Taxonomy Profile: Spinareoviridae 2022. Journal of General Virology 103:1–2.

3. Jia D, Zheng A, Wu Z, Xie L, Liu Q, Wei T, Chen Q, Chen H. 2012. Development of an insect vector cell culture and RNA interference system to investigate the functional role of Fijivirus replication protein. Journal of Virology.

4. Mao Q, Chen H, Ma Y, Wei T, Jia D, Zheng S, Han Q, Chen Q, Zhen S, Han Q, Chen H, Ma Y, Chen Q, Wei T. 2013. New Model for the Genesis and Maturation of Viroplasms Induced by Fijiviruses in Insect Vector Cells. Journal of Virology.

5. Maroniche GA, Mongelli VC, Peralta A V., Distéfano AJ, Llauger G, Taboga OA, Hopp HE, del Vas M. 2010. Functional and biochemical properties of Mal de Río Cuarto virus (Fijivirus, Reoviridae) P9-1 viroplasm protein show further similarities to animal reovirus counterparts. Virus Res 152:96–103.

6. Lenardón SL, March GJ, Nome SF, Ornaghi JA. 1998. Recent Outbreak of “Mal de Río Cuarto” Virus on Corn in Argentina. Plant Dis 82:448–448.

7. Marino de Remes Lenicov AM, Tesón A, Dagoberto E, Huguet N. 1985. Hallazgo de uno de los vectores del Mal de Río Cuarto virus en maíz. Gac Agronómica.

8. Arneodo JDD, Guzmán FA, Conci LR, Laguna IG, Truol GA. 2002. Transmission features of Mal de Río Cuarto virus in wheat by its planthopper vector Delphacodes kuscheli. Ann appl Biol 141:195– 200.

9. Llauger G, Melero R, Monti D, Sycz G, Huck-Iriart C, Cerutti ML, Klinke S, Mikkelesen E, Tijman A, Arranz R, Alfonso V, Arellano SM, Goldbaum, Fernando A, Sterckx Y, Carazo JM, Kaufman S, Dans P, del Vas M, Otero LH. 2023. A Fijivirus Major Viroplasm Protein Shows RNA-Stimulated ATPase Activity by Adopting Pentameric and Hexameric Assemblies of Dimers. mBio 14:e0002323.

10. Kumar R, Mehta D, Mishra N, Nayak D, Sunil S. 2021. Role of Host-Mediated Post-Translational Modifications (PTMs) in RNA Virus Pathogenesis. Int J Mol Sci 22:323–350.

11. Wu Y, Liu N, Zheng C, Li D, Li S, Wu J, Zhao S. 2024. Insights into the Complexity and Functionality of Plant Virus Protein Phosphorylation. Molecular Plant-Microbe Interactions. American Phytopathological Society 10.1094/MPMI-04-24-0034-CR.

12. Criglar JM, Anish R, Hu L, Crawford SE, Sankaran B, Prasad BVV, Estes MK. 2018. Phosphorylation cascade regulates the formation and maturation of rotaviral replication factories. Proc Natl Acad Sci U S A 115:E12015–E12023.

13. Papa G, Venditti L, Arnoldi F, Schraner EM. 2019. Recombinant rotaviruses rescued by reverse genetics reveal the role of NSP5 hyperphosphorylation in the assembly of viral factories. J Virol 1:1– 23.

14. Rogers S, Wells R, Rechsteiner M. 1986. Amino Acid Sequences Common to Rapidly Degraded Proteins: The PEST HypothesisNew Series.

15. Rechsteiner M, Rogers S. 1996. PEST sequences and regulation by proteolysis. Trends Biochem Sci 21:267–271.

16. Llauger G, de Haro LA, Alfonso V, del Vas M, Alejandro L, Haro D, Alfonso V. 2017. Interaction of Mal de Río Cuarto virus (Fijivirus genus) proteins and identification of putative factors determining viroplasm formation and decay. Virus Res 230:19–28.

17. Pulgar V, Marin O, Meggio F, Allende CC, Allende JE, Pinna LA. 1999. Optimal sequences for non-phosphate-directed phoshorylation by protein kinase CK1 (casein kinase-1) - A re-evaluation. Eur J Biochem 260:520–526.

18. Akita T, Higashiura A, Shimizu T, Pu Y, Suzuki M, Uehara-Ichiki T, Sasaya T, Kanamaru S, Arisaka F, Tsukihara T, Nakagawa A, Omura T. 2011. Crystallographic Analysis Reveals Octamerization of Viroplasm Matrix Protein P9-1 of Rice Black Streaked Dwarf Virus. J Virol 86:746–756.

19. Wu J, Li J, Mao X, Wang W, Cheng Z, Zhou Y, Zhou X. 2013. Viroplasm Protein P9-1 of Rice Black-Streaked Dwarf Virus Preferentially Binds to Single-Stranded RNA in Its Octamer Form, and the Central Interior Structure Formed by This Octamer Constitutes the Major RNA Binding Site. J Virol 87:12885–12899.

20. Papa G, Borodavka A, Desselberger U. 2021. Viroplasms: Assembly and Functions of Rotavirus Replication Factories. Viruses 13:1–11.

21. Mondal A, Potts GK, Dawson AR, Coon JJ, Mehle A. 2015. Phosphorylation at the Homotypic Interface Regulates Nucleoprotein Oligomerization and Assembly of the Influenza Virus Replication Machinery. PLoS Pathog 11.

22. Acker J, Wang X, Pardal AJ, Desirò D, Agarwal T, Colyer A, Tollervey A, Scrutton R, Haller C, Sherry L, Saar KL, Fominykh K, Johncock MLLY, Chong SH, Murray R, Terry J, Schmit JD, Calabrese AN, Knowles TPJ, Borodavka A. 2026. Phosphorylation tunes strain-specific protein condensation during rotavirus replication organelle assembly. EMBO Journal 10.1038/s44318-026-00814-z.

23. Sievers F, Wilm A, Dineen D, Gibson TJ, Karplus K, Li W, Lopez R, McWilliam H, Remmert M, Söding J, Thompson JD, Higgins DG. 2011. Fast, scalable generation of high-quality protein multiple sequence alignments using Clustal Omega. Mol Syst Biol 7.

24. Katoh K, Standley DM. 2013. MAFFT multiple sequence alignment software version 7: Improvements in performance and usability. Mol Biol Evol 30:772–780.

25. Robert X, Gouet P. 2014. Deciphering key features in protein structures with the new ENDscript server. Nucleic Acids Res 42.

26. Blom N, Sicheritz-Pontén T, Gupta R, Gammeltoft S, Brunak S. 2004. Prediction of post-translational glycosylation and phosphorylation of proteins from the amino acid sequence. Proteomics 10.1002/pmic.200300771.

27. Crooks GE, Hon G, Chandonia J-M, Brenner SE. 2004. 2004 Weblogo. Genome Res 14:1188–1190.

28. Engler C and Marillonnet S. 2014. Golden Gate Cloning, p. 119–131. In Valla Svein and Lale, R (ed.), DNA Cloning and Assembly Methods. Humana Press, Totowa, NJ.

29. Llauger G, Monti D, Adúriz M, Romão E, Dumón AD, Mattio MF, Wigdorovitz A, Muyldermans S, Vincke C, Parreño V, del Vas M. 2021. Development of Nanobodies against Mal de Río Cuarto virus major viroplasm protein P9-1 for diagnostic sandwich ELISA and immunodetection. Sci Rep 11.

30. Maroniche GA, Mongelli VC, Alfonso V, Llauger G, Taboga O, del Vas M. 2011. Development of a novel set of Gateway-compatible vectors for live imaging in insect cells. Insect Mol Biol 20:675–685.

31. Alfonso V, Maroniche GA, Reca SR, López MG, del Vas M, Taboga O. 2012. AcMNPV Core Gene ac109 Is Required for Budded Virion Transport to the Nucleus and for Occlusion of Viral Progeny. PLoS One 7.

32. Emsley P, Cowtan K. 2004. Coot: Model-building tools for molecular graphics. Acta Crystallogr D Biol Crystallogr 60:2126–2132.

33. Liebschner D, Afonine P V., Baker ML, Bunkoczi G, Chen VB, Croll TI, Hintze B, Hung LW, Jain S, McCoy AJ, Moriarty NW, Oeffner RD, Poon BK, Prisant MG, Read RJ, Richardson JS, Richardson DC, Sammito MD, Sobolev O V., Stockwell DH, Terwilliger TC, Urzhumtsev AG, Videau LL, Williams CJ, Adams PD. 2019. Macromolecular structure determination using X-rays, neutrons and electrons: Recent developments in Phenix. Acta Crystallogr D Struct Biol 75:861–877.

34. Meng EC, Goddard TD, Pettersen EF, Couch GS, Pearson ZJ, Morris JH, Ferrin TE. 2023. UCSF ChimeraX: Tools for structure building and analysis. Protein Science 32.

