## Supplementary material for "Phosphomimetic substitutions reveal a phosphorylation-sensitive regulatory region in the C-terminal arm of the fijivirus viroplasm protein P9-1": All supplementary figures and tables

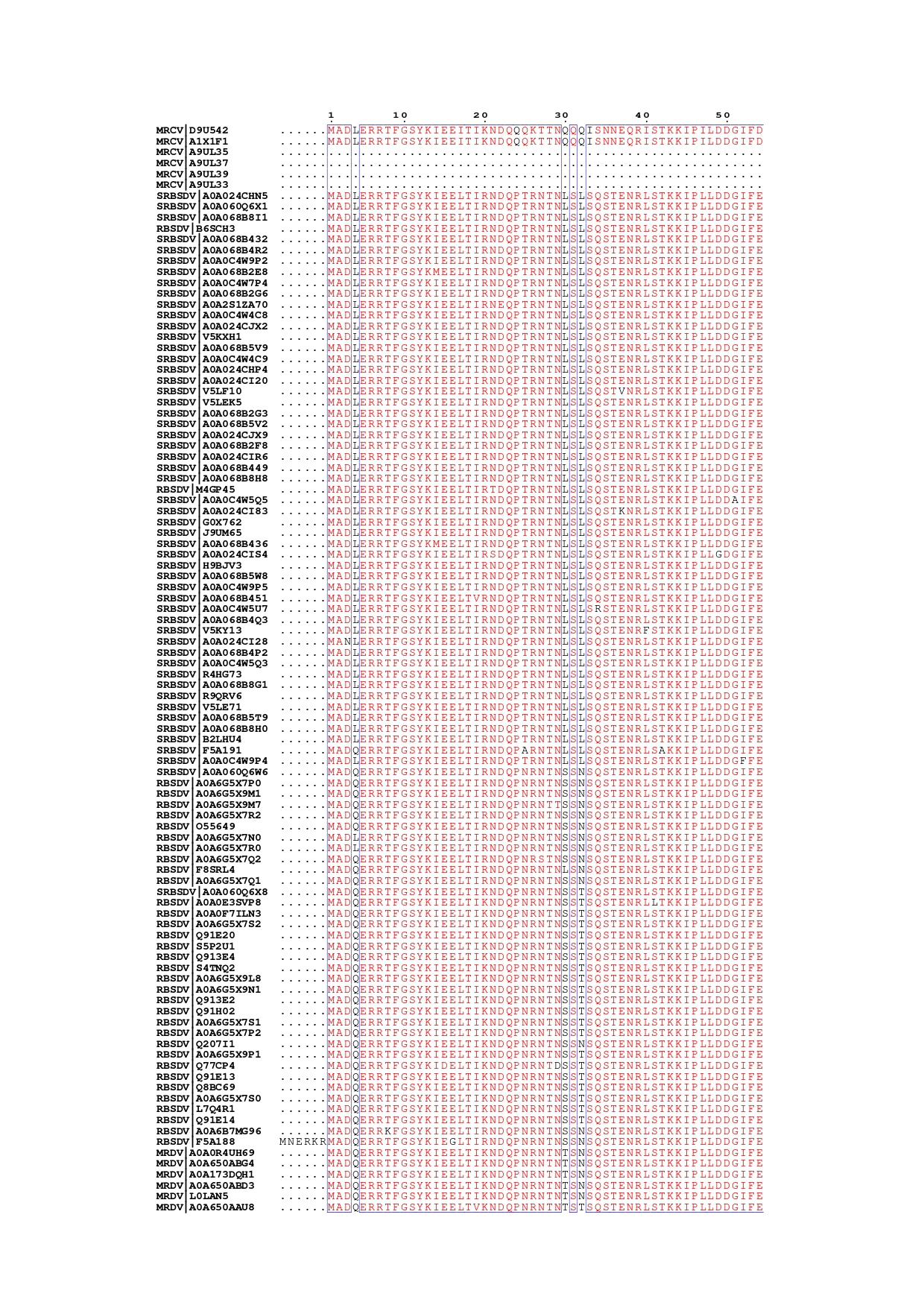

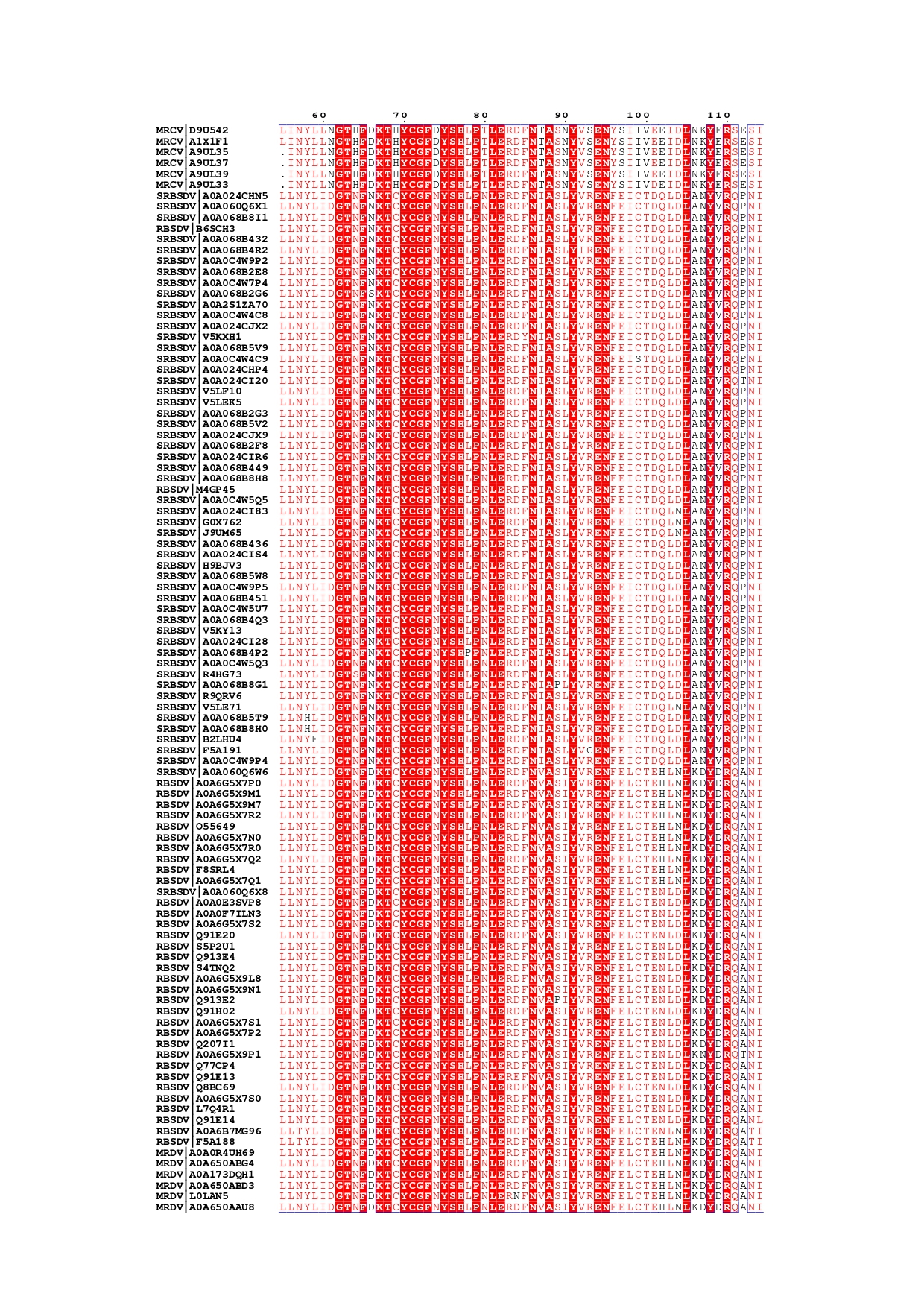

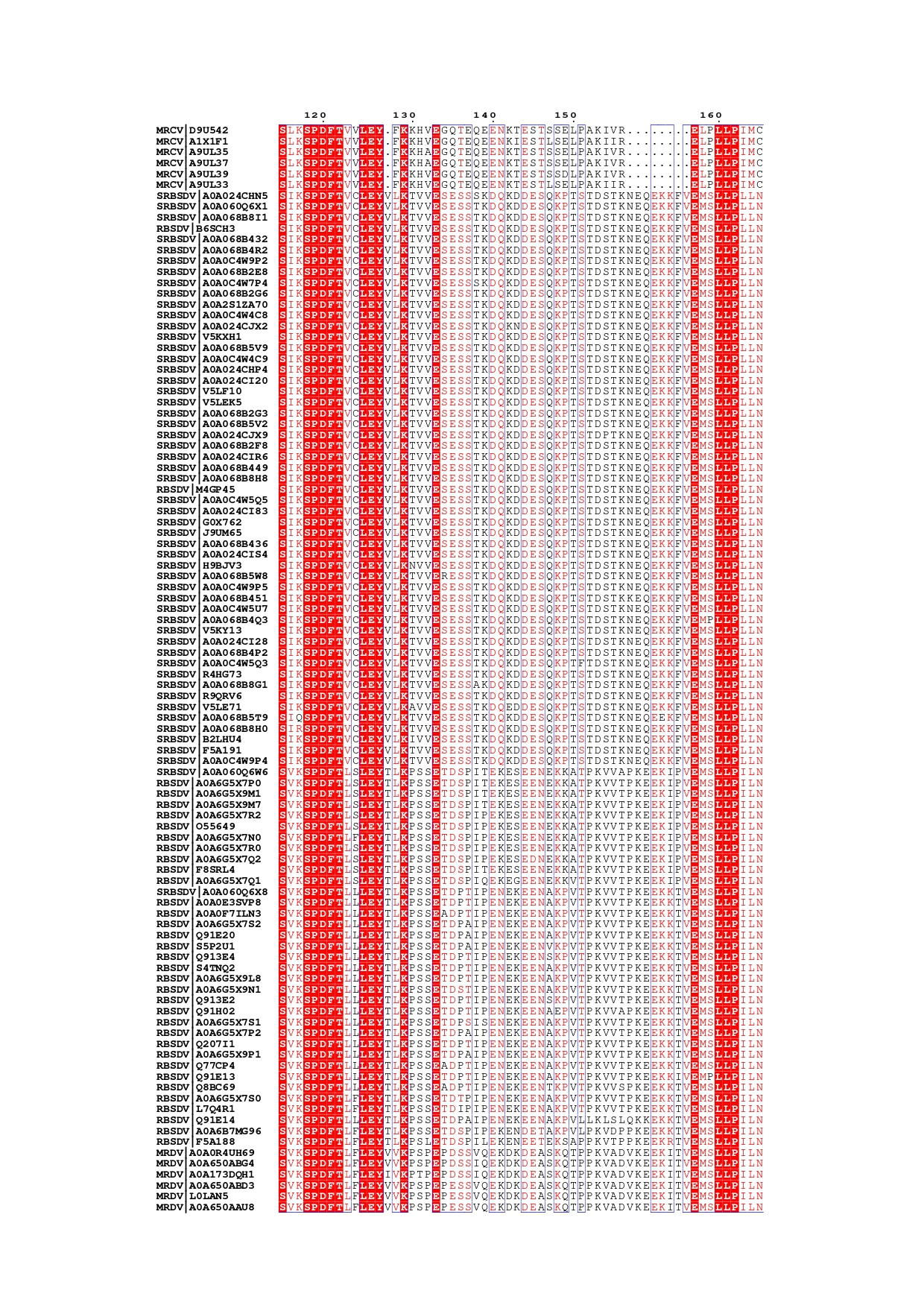

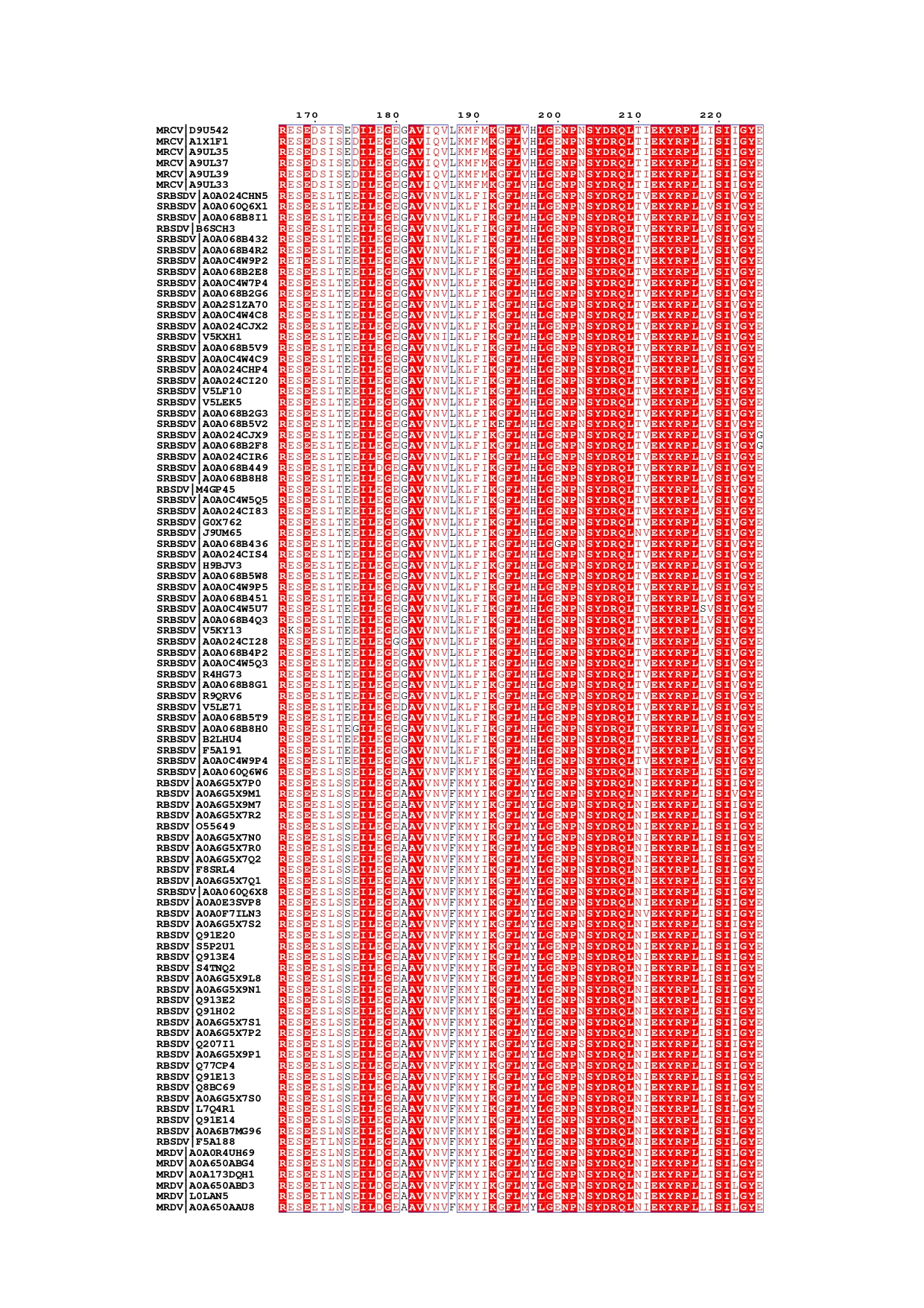

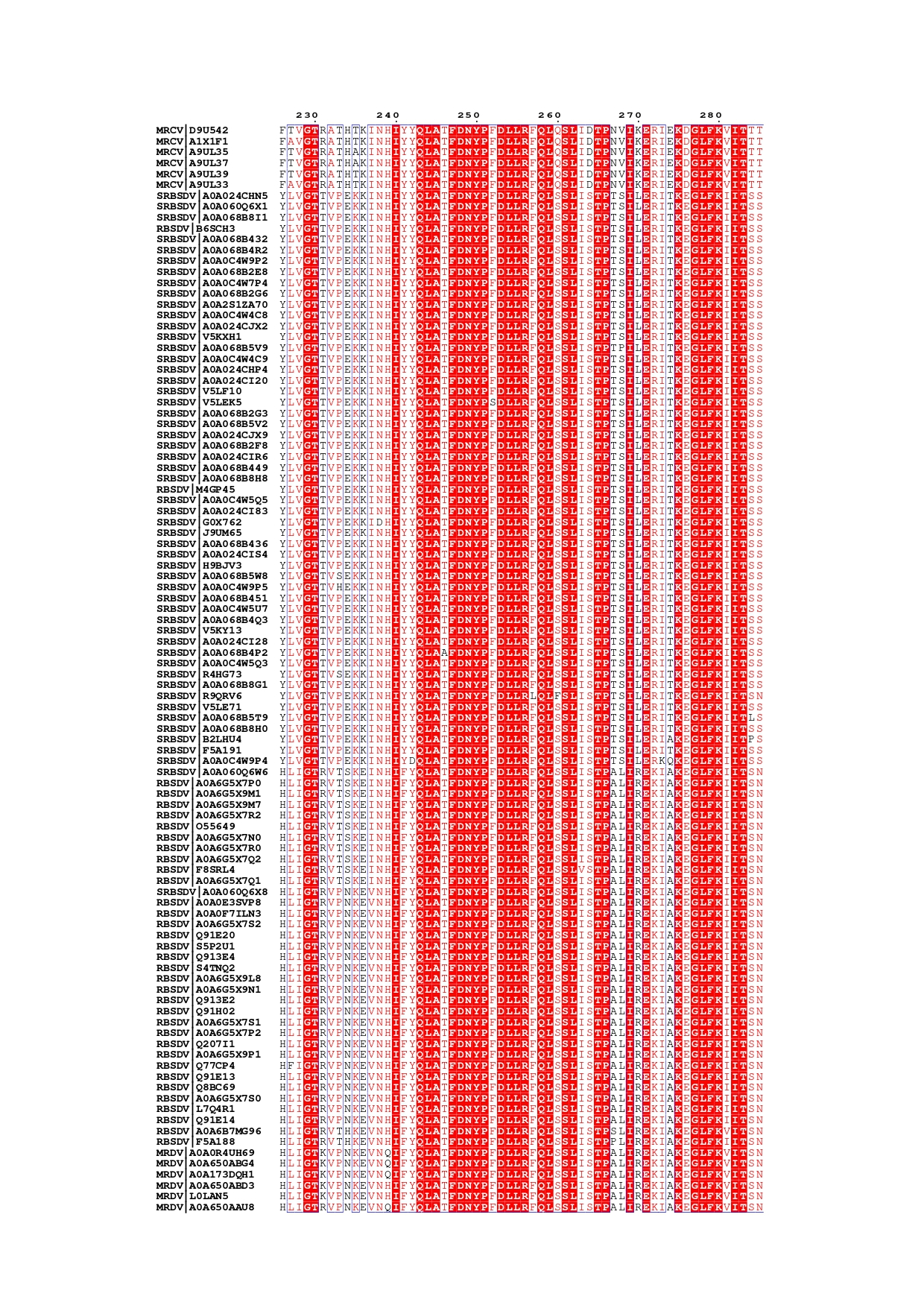

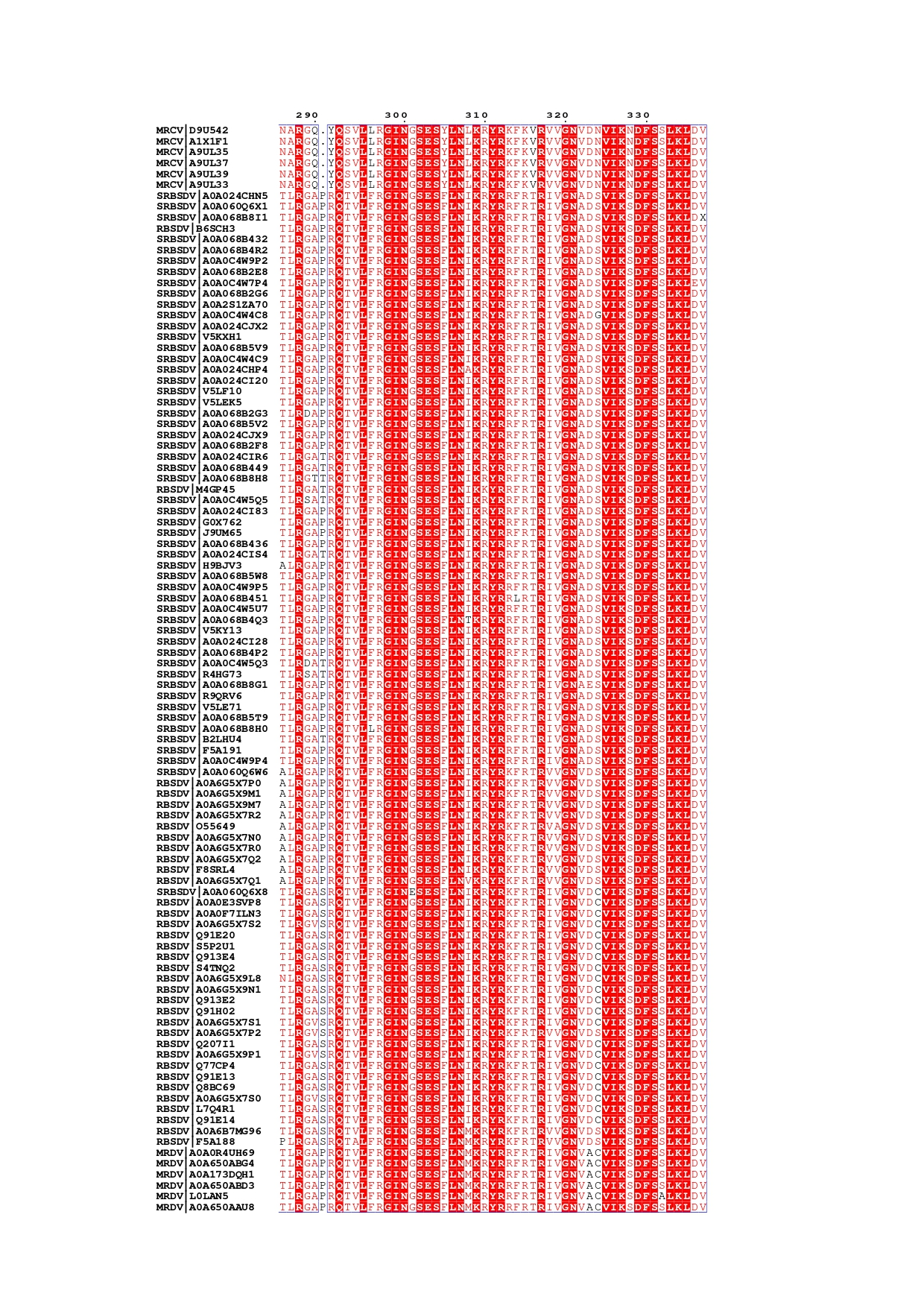

**Fig. S1A. Multiple sequence alignment of available fijivirus P9-1 proteins.** Alignments were generated using MAFFT v7 and visualized with ESPript 3. Strictly conserved residues are shown as white letters on a red background, conserved substitutions are indicated by red letters, and non-conserved residues are displayed in black.

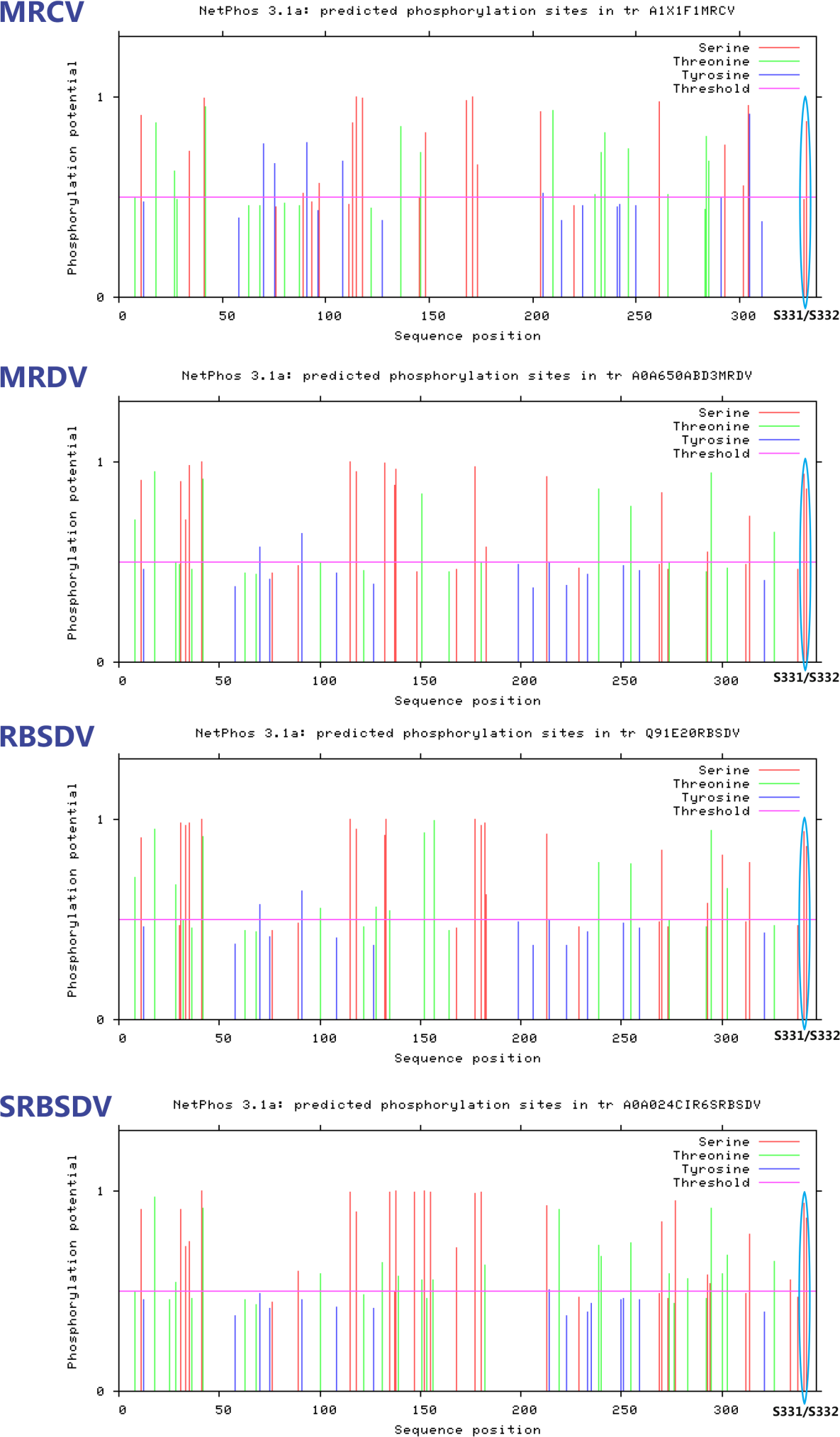

**Fig. S1B. NetPhos 3.1–predicted phosphorylation sites in fijivirus P9-1 proteins.** Predicted phosphorylation scores for P9-1 sequences from different fijiviruses: MRCV (A1X1F1), MRDV (A0A650ABD3), RBSDV (Q91E20), and SRBSDV (A0A024CIR6). NetPhos scores range from 0 to 1, with higher values indicating a greater probability of phosphorylation. Residues with scores above the default threshold (0.5) are considered positive predictions.

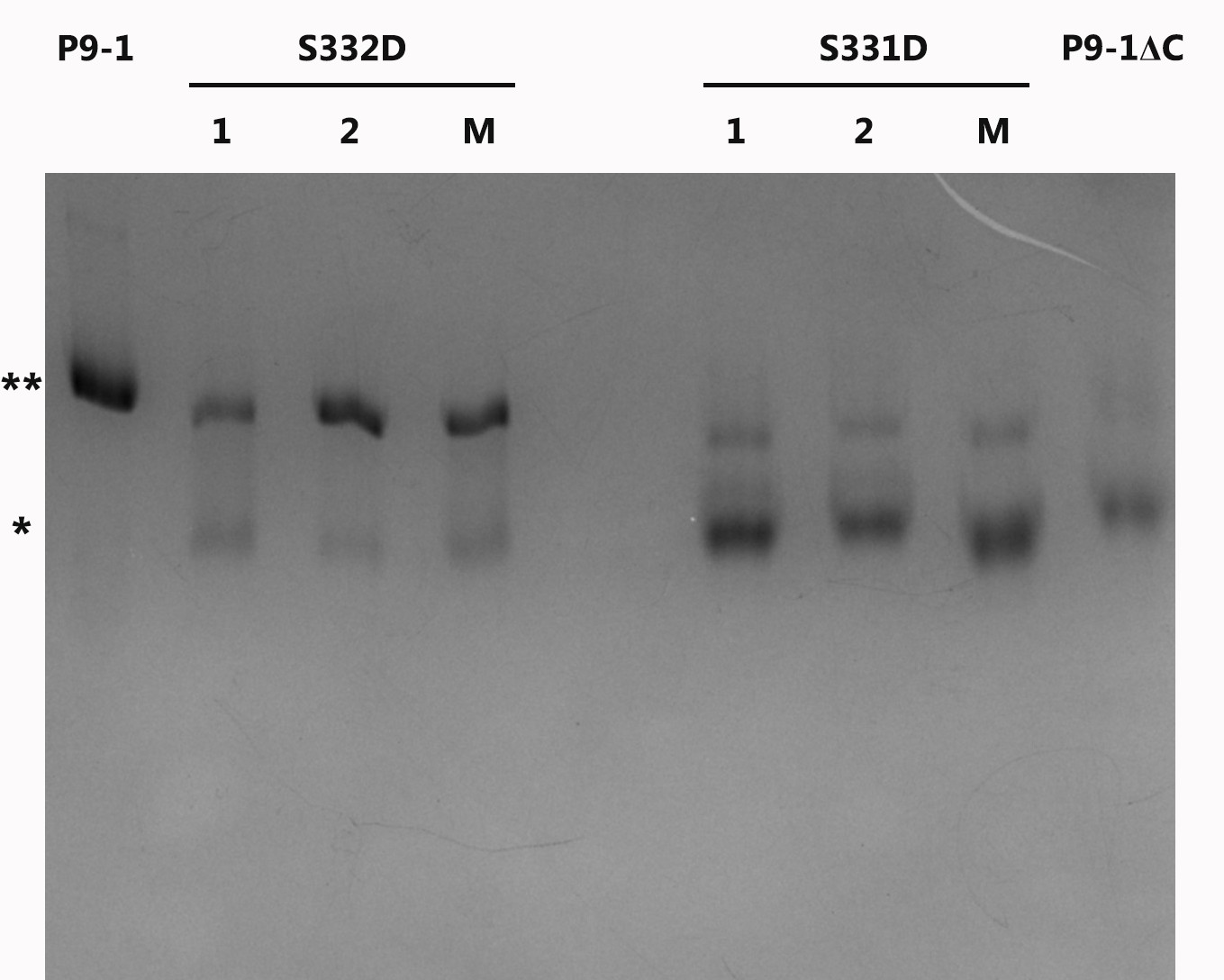

**Fig. S2. Rapid re-equilibration of P9-1 oligomeric species following SEC fractionation.** Gradient native PAGE (4–20%) of wild-type P9-1, P9-1 ΔC-arm, and the indicated mutants following bacterial expression, immobilized metal affinity chromatography (IMAC), and size-exclusion chromatography (SEC). Fractions labeled 1 and 2 correspond to peaks 1 and 2 from SEC analysis, respectively, and M represents a mixture of all SEC fractions. In all cases, 6 µM protein was loaded per lane. Asterisks indicate dimers (*), and double asterisks indicate higher-order multimers (**).

**Supplementary Table S1. Identification of ATP-dependent phosphorylation site in P9-1 by LC-MS/MS.** Purified recombinant P9-1 was incubated in the presence (+ATP; Kumar_1) or absence (−ATP; Kumar_2) of ATP and analyzed by LC-MS/MS. Peptides were identified by database searching, and phosphorylation-site localization confidence was evaluated using AScore.

| Protein | P9-1 |
| --- | --- |
| Residue No. | S145 |
| Peptide Sequence | HVEGQTEQEENKTESTSSELPAK |
| Modified Peptide Sequence | HVEGQTEQEENKTES(+79.97)TSSELPAK |
| Modification | Phosphorylation |
| Charge | 3+ |
| Observed m/z | 880.3892 |
| Peptide Mass (Da) | 2637.1443 |
| Mass Error (ppm) | -0.2 |
| RT (min) | 12.64 |
| -10LgP | 46.36 |
| AScore | 23.30 |
| Area (+ATP) | 545000 |
| Area (-ATP) | Not detected |
| Features (+ATP) | 1 |
| Features (-ATP) | 0 |
